# One-carbon Folate metabolism drives accelerated leaf expansion in a *Brassica rapa* hybrid

**DOI:** 10.64898/2026.12.09.772778

**Authors:** Cheng-Yen Chen, Donghui Hu, Eunyoung Chae, Naweed I. Naqvi

**Author notes:** Correspondence to: Naweed I. Naqvi or Cheng-Yen Chen.

## Abstract

- Rapid growth and leaf expansion are hallmarks of hybrid vigor that requires precise coordination of metabolic supply, growth promoters and cell division. However, the metabolic regulation that contributes to early heterotic growth remains unclear.
- Integrating metabolite profiling with phenotypic analyses, multivariate modeling, chemical genetics and exogenous application or inhibition, we identified a Tetrahydrofolate/5-formyl-THF-associated 1C-folate DNA synthesis pool as a metabolic module positively associated with early heterotic leaf expansion in an inter-subspecies *Brassica rapa* hybrid.
- In the *F*1 hybrid, chemical inhibition of dihydrofolate reductase by methotrexate (MTX) strongly suppressed early leaf expansion and abolished the better parent growth phenotype, whereas folinic acid co-treatment partially restored leaf growth and reactivated cell division via *BrDHFR* and *Bra.A03CYCB1;2* gene expression. Exogenous folinic acid treatment was sufficient in inducing leaf expansion in parent B9 and was associated with increased epidermal cell number, thus identifying a genotype-dependent response.
- These findings support a model in which an active one carbon-folate pool is required for MTX-sensitive maintenance of accelerated leaf expansion during hybrid vigor, in association with cell cycle progression and tissue expansion during an early developmental window.

## Introduction

Hybrid vigor, or heterosis, is a fundamental biological phenomenon in which hybrid progeny derived from genetically distinct parents exhibit superior performance. Over the past decades, multi-omics platforms have unraveled a variety of regulatory networks that contribute to growth heterosis, often highlighting the modulation of gene expression involved in photosynthesis, hormone signaling, and stress responsiveness (Fujimoto et al., 2012; Groszmann et al., 2015; Zhu et al., 2020; Yang et al., 2021). However, while these regulatory networks explain downstream physiological adaptations, the metabolic constraints that directly support tissue growth remain poorly understood. In leafy crops such as *Brassica rapa*, vegetative biomass accumulation is primarily driven by leaf expansion (Gu et al., 2023; Chen and Naqvi, 2025), which is a developmental process that requires coordinated cell division and expansion. Although *F*1 hybrids with growth heterosis exhibit marked increases in leaf size associated with elevated mitotic activity in young leaf primordia, cell division is highly resource-intensive and requires a continuous supply of metabolic building blocks (Gutierrez, 2009).

Folate-mediated one-carbon (1C) metabolism plays an important role in plant growth by transferring single-carbon units needed for nucleotide biosynthesis, amino acid metabolism, and epigenetic modifications (Jabrin et al., 2003; Gorelova et al., 2017; De Lepeleire et al., 2025). As the core of the network, tetrahydrofolate (THF) serves as the immediate currency of 1C flux, entering the metabolic loops to generate 5,10-methylene-THF. This intermediate represents a critical regulatory branch point: it can either be oxidized to 10-formyl-THF to support purine biosynthesis, or irreversibly reduced by methylenetetrahydrofolate reductase into 5-methyl-THF to fuel the methionine cycle (Ducker and Rabinowitz, 2017). Crucially, plants maintain a dynamic biochemical pool through 5-formyl-THF, a non-coenzymatic folate reservoir, which buffers transient fluctuations within the folate pool and 1C metabolism via the bypass synthesis of 5,10-methenyl-THF (Ducker and Rabinowitz, 2017). During leaf development, active cell division imposes a high demand for dTMP and purine precursors to maintain DNA replication, making folate availability and mitotically active folate pools potential constraints on cell cycle progression. Consequently, folate depletion triggers nucleotide starvation, replication stress, and cell cycle arrest, while optimal folate allocation promotes rapid cell division (Gorelova *et al*., 2017; De Lepeleire *et al*., 2025).

Although the genes and biochemical reactions underlying folate biosynthesis are well characterized (Rébeillé et al., 2006), three fundamental questions regarding the contribution of 1C-folate metabolism to heterosis remain unexplored: (i) whether folate-dependent metabolic modules can be distinguished from one another and associated with heterotic leaf expansion despite strong collinearity among individual metabolites (Nijhout et al., 2004; Li et al., 2021); (ii) whether hormonal cues act through 1C metabolism or contribute in parallel to heterotic growth; and (iii) whether heterotic growth reflects a prolonged growth period or an acceleration of developmental programs during early vegetative growth. Since individual metabolites in highly connected metabolic networks can show strong correlations that obscure their functional relationships (Schwender et al., 2014; Hochholdinger and Baldauf, 2018; Lerink et al., 2025), a multivariable framework combined with targeted chemical perturbation is needed to define functional pools and assess their contribution to heterotic growth.

In our study, we addressed these questions by integrating untargeted metabolomics, targeted folate profiling, multivariable modeling, and chemical perturbation in *Brassica rapa* inbred lines L58DH (B9; *Brassica rapa var. parachinensis,* maternal parent) and R-o-18 (B11; *Brassica rapa var. trilocularis*, paternal parent) and their *F*1 hybrid (B9 ⅹ B11). To define functional relationships among highly correlated folate intermediates, we evaluated whether the reliably quantified THF and 5-formyl-THF could be represented as an operational THF/5-formyl-THF-associated 1C-folate DNA synthesis pool and tested its association with leaf expansion. We further examined whether *trans*-zeatin riboside (*t*ZR)-associated growth signaling and the 1C-folate DNA synthesis pool contributed in parallel, rather than through a strictly linear hormonal-metabolic cascade. To probe the functional relevance of the 1C-folate DNA synthesis pool, we applied folinic acid to the parental lines and tested whether it promoted leaf expansion in a genotype-dependent manner. We then inhibited DHFR with methotrexate (MTX) in the *F*1 hybrid and analyzed whether folinic acid co-treatment could alleviate the resulting growth suppression. Together, these analyses allowed us to assess whether an active folate pool is functionally linked to, and required for the MTX-sensitive maintenance of, accelerated leaf expansion in the B9 ⅹ B11 hybrid, and whether heterotic leaf expansion reflects an accelerated developmental program during an early vegetative developmental window.

## Materials and Methods

### Plant materials and growth conditions

*Brassica rapa var. parachinensis* (L58DH; B9; kindly shared by Rick Amasino, University of Wisconsin-Madison, US) (Lou et al., 2020), *Brassica rapa var. trilocularis* (R-o-18; B11; kindly provided by Lars Østergaard (University of Oxford, UK) (Rusholme et al., 2007), and their derived *F*1 hybrid line (B9 ⅹ B11) were used in this study. Seeds were sown in the peat moss (BVB Substrates, Netherlands) and cultivated under long day conditions (16h:8h light:dark photoperiod) at 22°C with 60% relative humidity and 200 μmol m^−2^ s^−1^ light intensity. Plants were watered (1000 ml per day) and additional fertilizers (Hoagland basal salt mixture) were added once a week during the experiment (Chen and Naqvi, 2025).

### Chemical complementation assays

Stock solutions of THF (Sigma-Aldrich) and folinic acid calcium salt hydrate (Sigma-Aldrich) were prepared at a concentration of 5 mM in Milli-Q water. The stock solution of MTX (Sigma-Aldrich) was prepared in DMSO at a concentration of 10 mM, diluted with Milli-Q water to an intermediate concentration of 1 mM. To prevent chemical degradation and preserve maximum molecular stability, working solutions of THF (50 μM), folinic acid (50 μM), and MTX (10 μM) were freshly prepared prior to application by diluting the stocks with Milli-Q water, and the pH was adjusted to a range of 7.0-7.2 using sodium hydroxide. Tween 20 (0.1% v/v) was supplemented into working solutions. Mock control solution contained the corresponding vehicle concentration and 0.1% (v/v) Tween 20 in Milli-Q water.

Plants were randomly assigned to treatment groups before the first application. Foliar treatments were applied to whole plants. Therefore, the plant was considered the independent experimental unit for all treatment level comparisons. For the MTX inhibition and folinic acid rescue experiment, mock, MTX, and MTX + folinic acid plants were grown and treated within a single experimental batch. Foliar applications of THF and folinic acid were carried out daily for 7 days, using 10 ml per plant of the working solution homogeneously fine-sprayed onto 12 randomly assigned plants per treatment. For chemical inhibition, MTX was applied as a single foliar application at Day 0 using a total volume of 5 ml of the working solution homogeneously fine-sprayed onto 6 randomly assigned plants per treatment. For the chemical rescue assay, plants received a single foliar application of 10 μM MTX at Day 0, followed by daily foliar sprays of 50 μM folinic acid for 7 days (with a 30-60 min interval between MTX and folinic acid application at Day 0). To track the growth trajectories stimulated or inhibited by exogenous treatments, top-down orthogonal digital images of the entire plant were captured before each daily spray. At the end of the treatment, fourth true leaves were harvested for leaf area measurement, targeted metabolite profiling, and qRT-PCR.

### Metabolite extraction

Freeze-dried leaf powder (50 mg) was extracted twice with 500 μl of precooled 80% methanol (v/v) and internal standard FMOC-glycine (25 μg ml^-1^) under sonication in an ice bath for 15 min, and then centrifuged for 10 min at 14,000 rpm at 4°C. The supernatant was collected, and the pellet was extracted again. The combined supernatant was filtered using a 0.22 μm membrane filter and stored at -80 °C until further analysis.

### Untargeted LC-MS metabolic profiling and data processing

Untargeted metabolic profiling was performed using an Agilent 1290 Ultra-High Performance Liquid Chromatography (UHPLC) system coupled to an Agilent 6540 Quadrupole Time-of-Flight (QTOF) mass spectrometer equipped with a dual Agilent Jet Stream (AJS) electrospray ionization (ESI) source (Agilent Technologies, Santa Clara, CA, USA). Chromatographic separation was achieved on a Kinetex C18 column (100 mm length, 2.1mm inner diameter, 1.7 μm particle size, 100 Å, Phenomenex) maintained at 40°C, with a flow rate of 0.3 ml min^-1^ and an injection volume of 5 µL. Each extract was injected once.

The mobile phase comprised 0.1% (v/v) formic acid in LC-MS grade water (eluent A) and 0.1% (v/v) formic acid in LC-MS grade acetonitrile (eluent B). The gradient elution profile was programmed as follows: 0% B (0–1 min), 0–50% B (1–8 min), 50–95% B (8–12 min), 95% B (12–14 min), 95–0% B (14–14.1 min), and re-equilibration at 0% B (14.1–17 min). Mass spectrometry was performed in both positive and negative ESI mode under the following operational parameters: source temperature, 350°C; drying gas flow rate, 13 l min^-1^; nebulizer pressure, 45 psi; sheath gas temperature, 380°C; sheath gas flow rate, 12 l min^-1^; and capillary voltage, 3500 V. Full-scan mass spectra were acquired across a mass-to-charge ratio range of 100–1500 m/z.

Raw chromatographic spectral data (.d files) were initially inspected using Agilent MassHunter Qualitative Analysis Software (Agilent Technologies) and converted to open access .mzXML format using the MSConvert tool from the ProteoWizard software package. Deconvolution, peak picking, retention time alignment, and metabolite annotation were processed using MS-DIAL. Downstream multivariate statistical analyses, including principal component analysis (PCA), volcano plots, and heatmaps, were executed in R. Pathway enrichment and impact analyses were performed using MetaboAnalyst (v6.0) mapped against the Kyoto Encyclopedia of Genes and Genomes (KEGG) pathway database (Le et al., 2025).

### Targeted LC-MS/MS analysis of phytohormones and folate derivatives

Targeted quantification of phytohormones (IAA and *t*ZR) and folates (THF, 5-methyl-THF, and 5-formyl-THF) was performed using an Agilent 1290 Infinity II UHPLC system coupled to an Agilent 6495 Series Triple Quadrupole (QQQ) mass spectrometer equipped with an Agilent Jet Stream (AJS) electrospray ionization (ESI) source (Agilent Technologies, Santa Clara, CA, USA).

For phytohormone analysis, chromatographic separation was carried out on a Kinetex C18 column (100 mm length × 2.1 mm inner diameter, 1.7 µm particle size, 100 Å; Phenomenex). The autosampler was maintained at 4°C, and the injection volume was 5 µL. Separation was achieved at a constant flow rate of 0.3 ml min^-1^ using a binary solvent system consisting of 0.1% (v/v) formic acid in LC-MS grade water (eluent A) and 0.1% (v/v) formic acid in LC-MS grade acetonitrile (eluent B). The gradient elution program was set as follows: 2-20% B (0-5 min), 20-30% B (5-12 min), 30-100% B (12-12.1 min), 100% B (12.1-15 min), 100-2% B (15-15.1 min), and re-equilibration at 2% B (15.1-19 min). For folate analysis, separation was achieved on an ACQUITY Premier HSS T3 column (100 mm length × 2.1 mm inner diameter, 1.8 µm particle size, 100 Å; Waters) with the autosampler held at 4°C and an injection volume of 5 µL. The mobile phase comprised 5 mM aqueous ammonium acetate (eluent A) and LC-MS grade acetonitrile (eluent B) at a constant flow rate of 0.3 ml min^-1^. The gradient program was operated as follows: 5% B (0-1 min), 5-50% B (1-4 min), 50-95% B (4-6 min), 95% B (6-9 min), 95-5% B (9-9.1 min), and re-equilibration at 5% B (9.1-12 min). Each extract was injected once.

Each analyte was detected in its optimized ionization mode. Instrument source parameters were configured as follows: drying gas (N2) temperature, 280°C; drying gas flow rate, 12 l min^-1^; nebulizer gas pressure, 35 psi; sheath gas temperature, 350°C; sheath gas flow rate, 12 l min^-1^; and capillary voltage, 3000 V. Compound acquisition was executed in Multiple Reaction Monitoring (MRM) mode, with optimized precursor-to-product ion transitions, fragmentor voltages, and collision energies provided in **Table S1**.

### RNA extraction and quantitative real-time PCR (qRT-PCR)

Total RNA was extracted from 200 mg of *Brassica rapa* leaves by using RNeasy plant mini kit (Qiagen) according to the manufacturer’s protocol and cDNA was synthesized from 1 μg total RNA using the iScript cDNA Synthesis Kit (Bio-Rad). 1 μl of cDNA was amplified in KAPA SYBR FAST (Sigma-Aldrich) with 1 μM primers using the CFX96 Touch Real-Time PCR Detection System (Bio-Rad) in technical triplicate. Primers used in this study are listed in **Table S2** (Niu et al., 2020; Shohag et al., 2020; Wang et al., 2023; Yuan et al., 2024). Relative expression was calculated using the ΔΔCt method, with *BrPP2A* as the reference gene.

### Statistical analysis

All phenotypic measurements and macro-morphological traits were analyzed using R (version 4.6.1) and GraphPad Prism 8. The number of biological replicates (n) refers to the number of independently treated or harvested leaves analyzed within the experiment. qRT-PCR triplicates were averaged within each biological sample before statistical analysis and were not treated as independent biological replicates. Quantitative values are expressed as the mean ± standard deviation (SD) or mean ± standard error (SE), based on at least three biological replicates, as specified in each figure legend. Differences between two treatment groups were assessed using a two-tailed Student’s *t* test (\**P* < 0.05; \*\**P* < 0.01; \*\*\**P* < 0.001). For comparisons among parental lines and *F*1 hybrid, one-way analysis of variance (ANOVA) followed by a post-hoc Tukey’s Honestly Significant Difference (HSD) test was performed; different letters indicate significant differences at *P* < 0.05.

To evaluate mid-parent heterosis (MPH), pre-planned orthogonal linear contrasts were performed within a single-factor ANOVA framework (*r* = 3 biological replicates per genotype). The contrast *t*-statistics for MPH (*F*1 vs. Mid-Parent Value, MPV = [P1 + P2]/2) were calculated using the pooled Error Mean Square (EMS) derived from the ANOVA model to account for pooled variance across replicates:

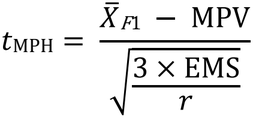

Raw *P*-values derived from the contrast *t*-test were computed using a two-tailed *t*-distribution (*df*_error_ = 6). To account for potential false positives arising from multiple hypothesis testing across the global metabolome, *P*-values were adjusted using the Benjamini-Hochberg False Discovery Rate (FDR) procedure. Features with FDR < 0.05 were considered significant.

To explore the associations between metabolic features, hormonal levels, and leaf expansion within the representative experiment, subsampling without replacement was used to match replicate sample sizes across datasets (N = 6 plants for leaf area; K = 3 for pathway activity scores; K = 4 for targeted folate pools; K = 5 for IAA and *t*ZR levels). For each of 1,000 iterations, leaf-area observations were randomly subsampled without replacement to size K per genotype and paired with corresponding metabolic or hormonal observations. Resampling was used only to align asymmetric datasets and did not generate additional independent replicates.

To examine the relationship between folate intermediates and leaf expansion while accounting for collinearity, ordinary least-squares multiple linear regression was performed using individual folate intermediates (THF, 5-formyl-THF, and 5-methyl-THF) or functionally defined folate pools (DNA synthesis pool and methylation pool) as predictors. Partial residual plots and partial correlations were calculated using the *ppcor* package to estimate the partial association of each predictor with leaf area while adjusting for the other predictors.

To explore whether *t*ZR concentration and the THF/5-formyl-THF-associated 1C-folate DNA synthesis pool were associated with leaf expansion through a mediated pathway or through parallel associations, an exploratory structural equation model was fitted using the *lavaan* package with 1,000 bootstrap resamples. The model included *t*ZR concentration as an explanatory variable, THF/5-formyl-THF-associated 1C-folate pool as a candidate mediator, and 21 DAS total leaf area as the response variable. Standardized path coefficients, bootstrap standard errors (SE), and bootstrap *P*-values were estimated for direct, indirect, and total effects. Because the model was based on a small number of genotype-level observations and combined measurements collected at different developmental stages, it should be interpreted as exploratory and hypothesis-generating rather than as evidence of causal mediation.

## Results

### Comparative phenotyping and metabolomics of Brassica rapa inbreds and their F1 hybrid reveals early enrichment of folate metabolism

To establish a physiological framework for analyzing growth heterosis, we used two distinct *Brassica rapa* inbred lines, L58DH (*var. parachinensis*, B9, Choy sum) and R-o-18 (*var. trilocularis*, B11, Yellow sarson) (Rusholme *et al*., 2007; Lou *et al*., 2020), and their stable *F*1 hybrid (B9 ⅹ B11). At 21 DAS, the *F*1 hybrid showed a visibly larger rosette than both inbred parents **(Fig. 1a)**. The maternal line B9 had compact, rosette-shaped leaves with constrained expansion, whereas the paternal line B11 had elongated blades with serrated leaves. Quantitative analysis of total leaf area at 21 DAS confirmed better-parent leaf expansion in the *F*1 hybrid **(Fig. 1b)**, consistent with the superior vegetative growth of B9 ⅹ B11.

**Figure 1:**
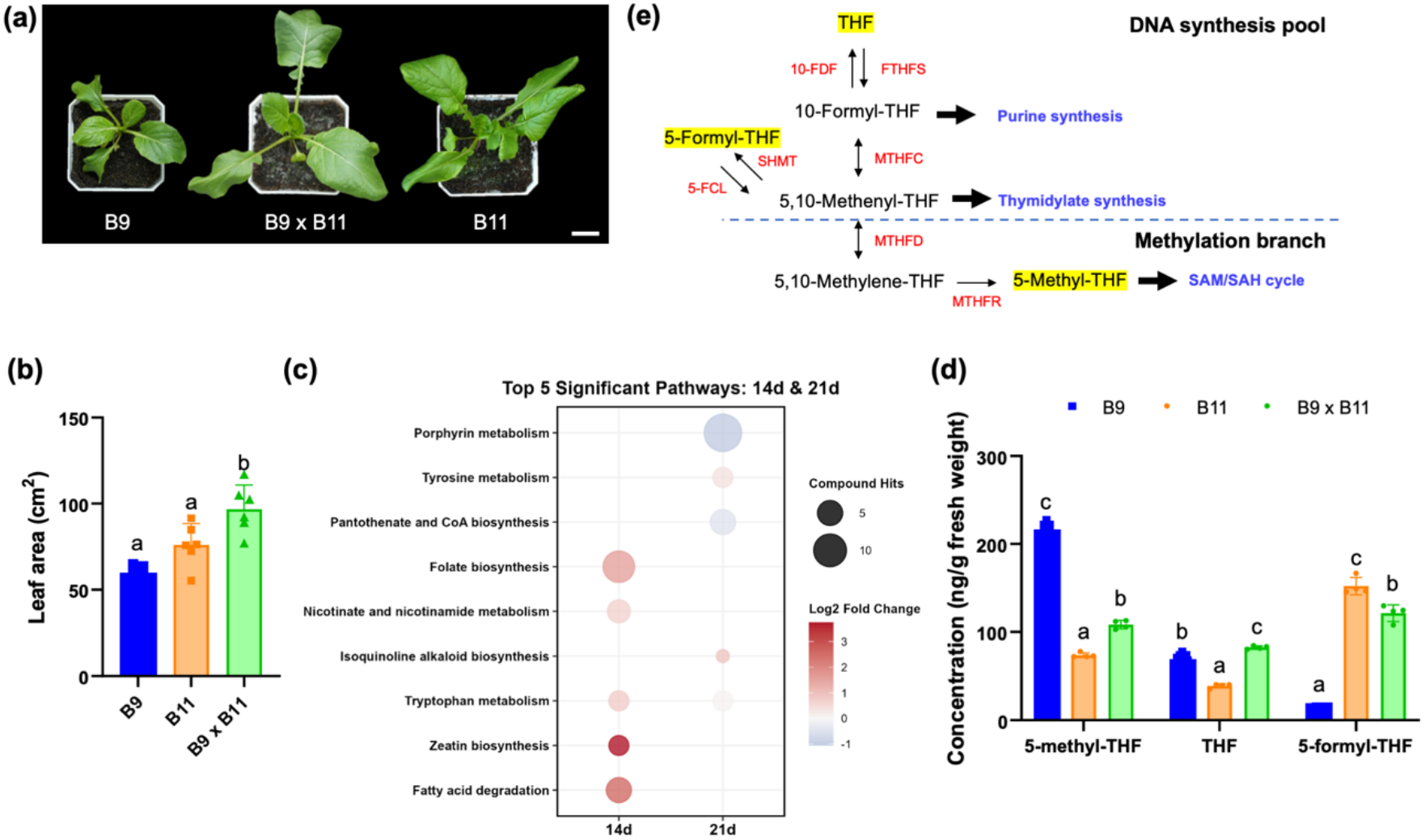
Heterotic leaf expansion and early metabolic remodeling in a *Brassica rapa* hybrid. (a) Representative phenotypes of the maternal inbred line B9, paternal inbred line B11, and their *F*1 hybrid B9 ⅹ B11 at 21 days after sowing (DAS). Scale bar, 3 cm. (b) Total leaf area of the three genotypes at 21 DAS. Data are presented as means ± SD (n = 6 plants per genotype). (c) Pathway enrichment analysis of differentially accumulated metabolic features in the hybrid at 14 and 21 DAS using the mummichog algorithm and the *Arabidopsis thaliana* KEGG pathway library in MetaboAnalyst. The five selected pathways at each stage are shown. Dot color indicates log_2_(Hybrid/Mid-parent average), and dot size indicates the number of features assigned to each pathway. (d) Targeted LC-MS/MS quantification of 5-methyl-THF, THF, and 5-formyl-THF at 14 DAS. Concentrations are expressed as ng g^-1^ fresh weight. Data are means ± SD of 4 plants per genotype. (e) Schematic of the one-carbon (1C) folate metabolic network, illustrating the DNA synthesis-oriented folate compartment and methylation branch. Quantified THF and 5-formyl-THF were combined into an operational THF/5-formyl-THF-associated 1C-folate DNA synthesis pool. Other folates in the upper compartment are shown for biochemical context but were not quantified. 5-methyl-THF represents the methylation branch. Different letters in (b) and (d) indicate significant differences among genotypes within each comparison (one-way ANOVA followed by Tukey’s HSD test, *P* < 0.05).

Given that rapid leaf expansion requires systemic metabolic remodeling, we performed global metabolomics profiling of developing leaves at 14 and 21 DAS. Principal component analysis (PCA) across ∼13,000 detected metabolic features revealed separation among B9, B11, and their *F*1 hybrid **(Figs S1a, S2a; Dataset S1)**. Volcano plots and hierarchical clustering heatmaps showed a temporal metabolic reconfiguration in the *F*1 hybrid, shifting from widespread feature upregulation at 14 DAS to a more differentiated metabolic profile at 21 DAS (**Figs S1b, S1c, S2b, S2c**). Pathway enrichment analysis based on differentially accumulated metabolites (DAMs) revealed a clear temporal shift in the metabolic program of B9 ⅹ B11 **(Fig. 1c; Table S3)**. At 14 DAS, the metabolic profile of the *F*1 hybrid was enriched for folate biosynthesis, nicotinate and nicotinamide metabolism, tryptophan metabolism, and zeatin biosynthesis, which may reflect an increased demand for nucleotide and structural precursors during active cell proliferation (Rébeillé *et al*., 2006; Perrot-Rechenmann, 2010; Wu et al., 2021a; Araújo et al., 2024). At 21 DAS, the metabolic profile shifted towards secondary metabolism and defense-related pathways, characterized by enrichment of tyrosine metabolism and isoquinoline alkaloid biosynthesis, whereas primary metabolic pathways, including porphyrin and pantothenic acid/CoA biosynthesis, were downregulated. These dynamics align with early metabolic remodeling preceding better-parent leaf expansion in the *F*1 hybrid.

### Functional segregation of folate intermediates identifies a 1C-folate DNA synthesis pool associated with heterotic leaf expansion

To examine the association between early metabolic profiles and later leaf expansion, we compared pathway activity scores at 14 DAS with total leaf area at 21 DAS. We implemented a non-replacement resampling workflow with 1,000 independent iterations to align the metabolomics and phenotypic datasets. Pearson correlation analysis revealed a positive but non-significant association between folate biosynthesis at 14 DAS and total leaf area at 21 DAS (*R* = 0.6543, *P* = 0.08794) **(Fig. S3a; Dataset S2)**, whereas nicotinate and nicotinamide metabolism displayed a weak association (*R* = 0.2903, *P* = 0.4714) **(Fig. S3b; Dataset S2)**.

Although the folate biosynthesis association did not reach the nominal significance threshold, its correlation coefficient was higher than that of nicotinate and nicotinamide metabolism, prompting its selection as a target for further analysis.

Since pathway activity scores aggregate multiple intermediates and may obscure changes in individual metabolites, we performed targeted LC-MS/MS profiling of core folate intermediates **(Fig. 1d)**. The folate profiles differed among the parental lines and the *F*1 hybrid: B9 was enriched in 5-methyl-THF abundance, whereas B11 accumulated 5-formyl-THF. B9 ⅹ B11 displayed a distinct folate profile, with THF abundance exceeding that of both parental lines. These genotype-specific profiles motivated a quantitative evaluation of individual folate intermediates in relation to leaf expansion **(Fig. 1e)**. To translate these metabolic signatures into a predictive framework, we constructed an unclustered multiple linear regression model using THF, 5-formyl-THF, and 5-methyl-THF as predictors **(Table 1)**. Although this model was statistically significant (*P*_global_ = 0.0168), the individual folate intermediates were highly collinear. Consequently, multicollinearity increased the uncertainty of the individual coefficient estimates, rendering 5-formyl-THF (*β* = 0.083, *P* = 0.9261) and 5-methyl-THF (*β* = -0.214, *P* = 0.8115) non-significant and leaving THF as the only statistically significant predictor (*β* = 0.768, *P* = 0.0190).

**Table 1.** Comparison of multiple linear regression models predicting leaf area expansion in *Brassica rapa* based on unclustered individual folates versus functionally segregated metabolic pools.

| **Model** | **Variable** | **Parameter estimate (*β*)** | **Standard error (SE)** | ***P* value** | ***P<sub>global</sub>*** |
|---|---|---|---|---|---|
| Individual folates | THF | 0.768 | 0.262 | 0.0190 | 0.0168 |
|  | 5-formyl-THF | 0.083 | 0.867 | 0.9261 |  |
|  | 5-methyl-THF | -0.214 | 0.867 | 0.8115 |  |
| Functional segregation | THF+5-formyl-THF<br>(DNA synthesis pool) | 0.653 | 0.193 | 0.0081 | 0.0055 |
|  | 5-methyl-THF<br>(Methylation branch) | 0.360 | 0.170 | 0.0635 |  |

n = 12 observations across three genotypes (n = 4 per genotype matched via randomized block resampling)
Model intercepts are omitted from the main table rows for clarity (Individual folates intercept = 49.620, *P* = 0.7993
Functional segregation intercept = -72.556, *P* = 0.1991)

To reduce collinearity and distinguish biochemically distinct folate compartments, we aggregated the reliably quantified THF and 5-formyl-THF into an operational THF/5-formyl-THF-associated 1C-folate DNA synthesis pool (Rébeillé *et al*., 2006). THF is the central carrier of 1C units and can be converted to 5, 10-methylene-THF, which supports thymidylate and purine biosynthesis, whereas 5-formyl-THF functions as a folate reservoir that can replenish 5,10-methenyl-THF and thereby buffer the 1C units required for DNA synthesis-related metabolism. In contrast, 5-methyl-THF was assigned to the methylation branch because it is committed to the methionine/SAM cycle (Rébeillé *et al*., 2006) **(Fig. 1e)**. 5,10-methenyl-THF, 10-formyl-THF, and 5, 10-methylene-THF are chemically labile and were not reliably quantifiable in our targeted LC-MS/MS workflow. Therefore, the DNA synthesis pool is interpreted as a measurable proxy for the DNA synthesis-oriented folate compartment rather than as a complete inventory of all DNA synthesis-related folate derivatives.

Consequently, the functionally segregated model was also statistically significant (*P*_global_ = 0.0055) **(Fig. 2a**; **Table 1)**. To estimate the partial association of each module with leaf area, we performed partial correlation analysis on the joint model. After controlling for the methylation branch, the DNA synthesis pool exhibited a significant partial association with leaf area (partial *R*^2^ = 0.5599, partial *P* = 0.0081) **(Fig. 2b**; **Table 1)**, while the methylation branch showed a weaker and non-significant partial association when controlling for the DNA synthesis pool (partial *R*^2^ = 0.3322, partial *P* = 0.0635) **(Fig. 2c**; **Table 1)**. These results indicate that, across the three genotypes, the DNA synthesis pool, rather than the methylation branch, is more strongly associated with leaf expansion in the exploratory model.

**Fig 2.**
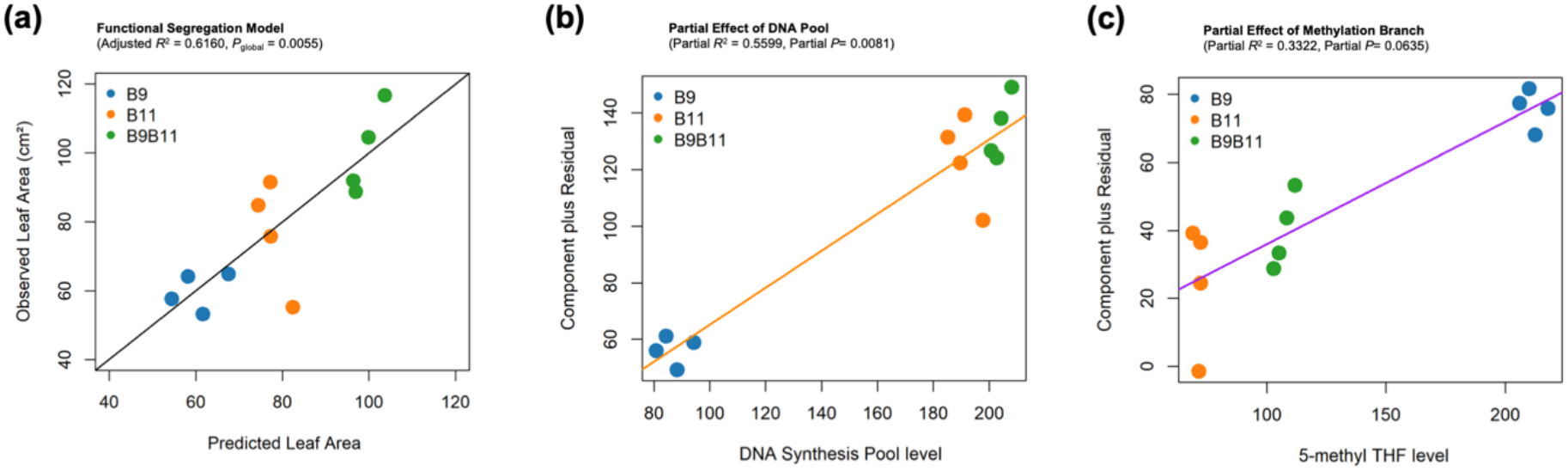
Exploratory multivariable analysis of folate pool and leaf expansion. (a) Observed total leaf area at 21 DAS plotted against the values fitted by a multiple linear regression model using the operational DNA synthesis pool (THF + 5-formyl-THF) and methylation branch (5-methyl-THF). The solid line indicates the 1:1 prediction fit. (b, c) Partial residual plots showing the association of leaf area with the DNA synthesis pool after adjustment for the methylation branch (b), and with the methylation branch after adjustment for the DNA synthesis pool (c). Colors indicate B9 (blue), B11 (orange), and B9 × B11 (green). Folate measurements comprised 4 plants per genotype, whereas leaf area was measured in 6 plants per genotype. Four leaf-area observations per genotype were subsampled without replacement and paired with the folate measurements, yielding 12 aligned observations for model fitting. Resampling did not generate additional independent biological replicates.

### tZR and 1C-folate DNA synthesis pool are associated with heterotic leaf expansion

To determine whether folate metabolism is associated with phytohormone signaling, we expanded our profiling to phytohormone biosynthetic pathways enriched during the early developmental stage **(Fig. 1c; Table S3)**. Targeted LC-MS/MS quantification of indole-3-acetic acid (IAA) and *trans*-zeatin riboside (*t*ZR) at 14 DAS revealed a significant transgressive accumulation of both phytohormones in the B9 ⅹ B11 compared to both parental lines **(Figs S4a, S4b)**. Pearson correlation analysis showed that leaf area was positively correlated with *t*ZR levels (*R* = 0.679, *P* = 0.006758), whereas it exhibited only a weak, non-significant correlation with IAA levels (*R* = 0.425, *P* = 0.1271) **(Figs S4c, S4d)**.

Given that both cytokinin signaling and folate metabolism are implicated in cellular proliferation (Jabrin *et al*., 2003; Wu *et al*., 2021a), we explored their associations with leaf area using an exploratory structural equation model **(Fig. S5)**. We examined a model in which *t*ZR was hypothesized to be associated with leaf area through the THF/5-formyl-THF-associated 1C-folate DNA synthesis pool. The model did not support a linear cascade: the direct association between the 1C-folate DNA synthesis pool and leaf area remained significant after accounting for *t*ZR (*β* = 0.531, *P* < 0.001). In parallel, *t*ZR maintained a direct association with leaf area (*β* = 0.615, *P* < 0.001). However, neither the path from *t*ZR to the 1C-folate DNA synthesis pool (*β* = 0.412, *P* = 0.117) nor the indirect effect (*β* = 0.219, *P* = 0.128) reached statistical significance. Taken together, these findings do not support a model that *t*ZR acts on leaf area exclusively through the 1C-folate DNA synthesis pool.

Instead, *t*ZR and the THF/5-formyl-THF-associated folate pool each exhibited a direct association with leaf area in the exploratory model, suggesting complementary but not resolved contributions of developmental signaling and biosynthetic capacity to leaf expansion (Jabrin *et al*., 2003; Gorelova *et al*., 2017; De Lepeleire *et al*., 2025). Because the 1C-folate DNA synthesis pool provided a significant direct association with leaf area and is biochemically linked to nucleotide biosynthesis, we further probed this folate module using exogenous chemical complementation.

### Exogenous 5-formyl-THF alters folate metabolism and cell cycle gene expression in a genotype-specific manner

To determine whether exogenous folinic acid can alter leaf expansion, we performed chemical complementation assays on parental lines from 14 to 21 DAS. Given the chemical instability of THF (Wusigale and Liang, 2020), we applied folinic acid (5-formyl-THF), a stable derivative of the 1C-folate DNA synthesis pool, for daily foliar applications **(Fig. 3a)**. under the tested conditions **(Fig. S6)**. Folinic acid induced a progressive divergence in relative leaf expansion in B9 beginning at Day 3, leading to a substantial increase by Day 7 (4.59-fold in folinic acid versus 3.87-fold in mock; *P* < 0.01) **(Fig. 3b)**. Conversely, B11 exhibited a limited response to folinic acid, with closely overlapping growth trajectories between treated and mock plants (5.27-fold in folinic acid versus 4.81-fold in mock) **(Fig. 3b)**.

**Fig 3.**
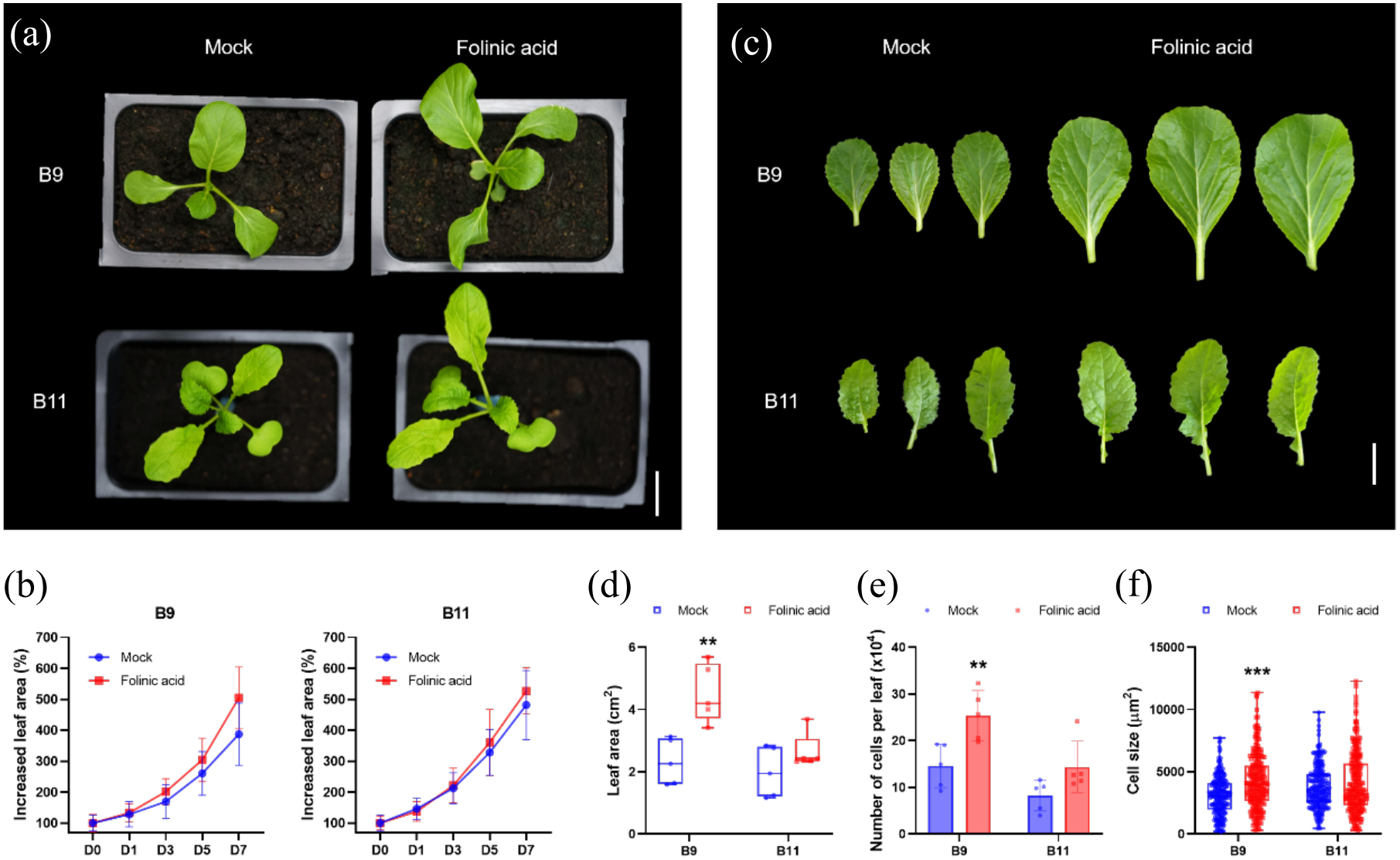
Folinic acid promotes leaf expansion and alters epidermal cell number and size in B9. (a) Representative phenotypes of B9 and B11 at 21 DAS after daily foliar application of mock or 50 μM folinic acid from 14 to 21 DAS. Scale bar, 3 cm. (b) Relative leaf-area trajectory during treatments. Data represent means ± SD (n = 12 plants per genotype per treatment). (c) Representative fourth true leaves at 21 DAS. Scale bar = 1 cm. (d) Fourth true leaf area at 21 DAS (n = 5 plants per genotype per treatment; one leaf per plant). (e) Estimated total epidermal cell number per fourth true leaf, calculated as mean cell density multiplied by leaf area (n = 5 plants per genotype per treatment). (f) Epidermal cell area measured in a defined mid-blade region. Forty-eight cells were measured per leaf from 5 plants per genotype per treatment, yielding 240 cell measurements per group. Cells were subsamples, and statistical comparisons used leaf-level means (n = 5 plants per group). Boxes reveal the first quartile, median, and third quartile; whiskers indicate the minimum and maximum values. Asterisks represent significant differences from the corresponding mock control (two-tailed Student’s *t*-test: \**P* < 0.05, \*\**P* < 0.01, \*\*\**P* < 0.001).

To elucidate the cellular basis of the folinic acid response, we analyzed the fourth true leaf that emerged and developed entirely within the 7-day treatment window. Folinic acid increased fourth true leaf area in B9, whereas B11 displayed no significant phenotypic response **(Figs 3c, 3d)**. Quantitative histomorphology profiling of leaf epidermal cells uncovered a genotype-specific cellular response **(Figs 3e, 3f, S7)**. In B9, folinic acid stimulated leaf growth accompanied by a dual cellular response involving significant increases in total epidermal cell number as well as epidermal cell size. In contrast, B11 maintained steady baseline levels for both total epidermal cell number and cell size. These results indicate a genotype-dependent response to folinic acid, involving changes in both cell proliferation and cell expansion in B9.

To establish the molecular framework linking folate availability to cell proliferation, we examined the transcriptional regulation of G2/M-phase cyclin genes (*Bra.A02CYCB1;2*, *Bra.A03CYCB1;2*, and *Bra.A10CYCB4;2*) (Niu *et al*., 2020; Wang *et al*., 2023), and the central folate enzyme *dihydrofolate reductase* (*BrDHFR*) in fourth true leaves (Shohag *et al*., 2020) **(Fig. 4a)**. Folinic acid selectively triggered a significant up-regulation of *Bra.A03CYCB1;2* in B9, whereas *Bra.A02CYCB1;2* and *Bra.A10CYCB4;2* remained transcriptionally unaffected. In B11, treatment induced a distinct response, causing a significant down-regulation of *Bra.A10CYCB4;2* without altering *Bra.A02CYCB1;2* or *Bra.A03CYCB1;2*. Notably, *BrDHFR* expression was significantly down-regulated in both B9 and B11 following folinic acid application, indicating that folinic acid triggered a conserved transcriptional feedback in both parental lines.

**Fig 4.**
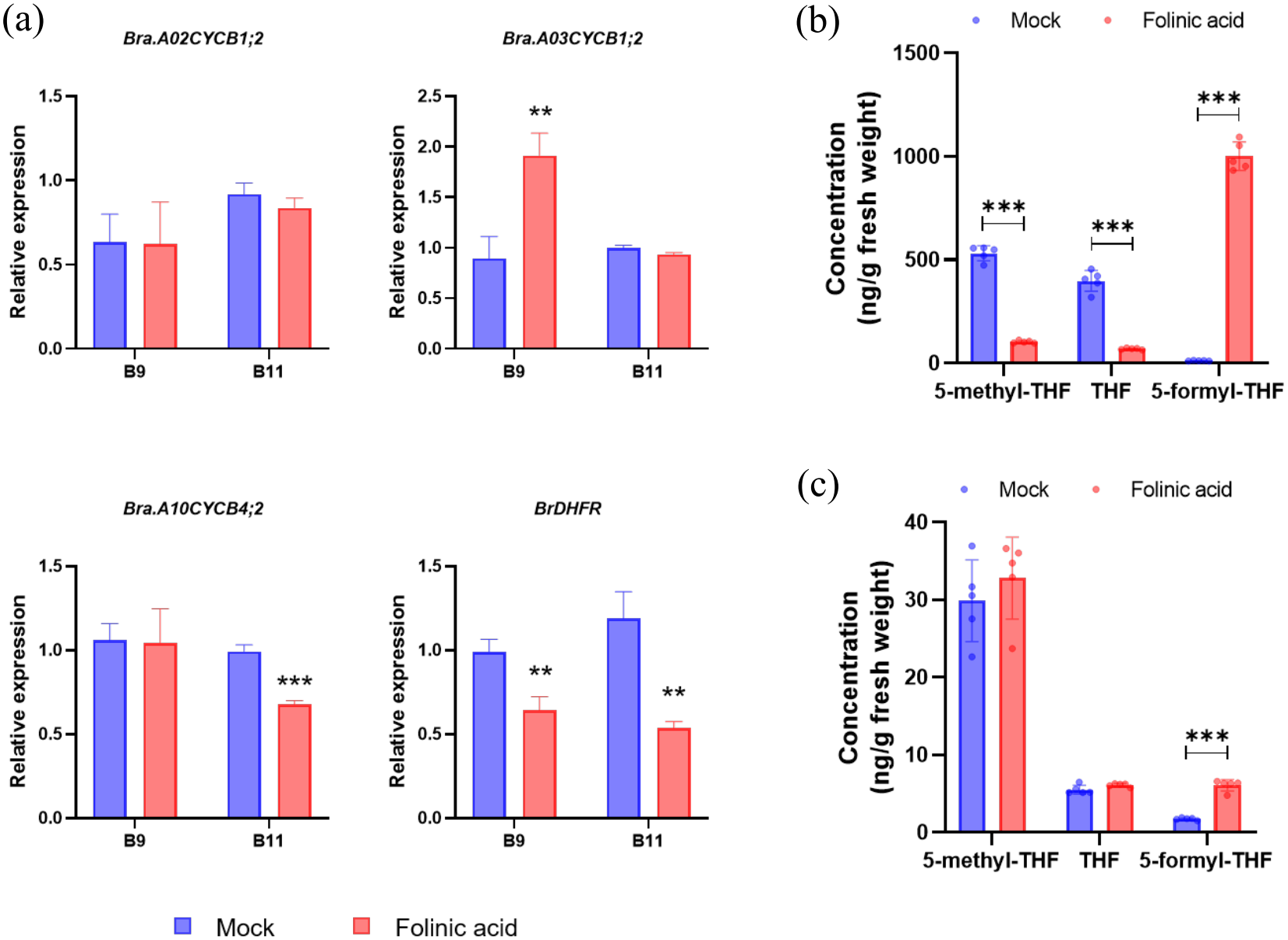
Genotype-dependent transcriptional and folate-pool responses to folinic acid. (a) Relative expression of *Bra.A02CYCB1;2*, *Bra.A03CYCB1;2*, *Bra.A10CYCB4;2*, and *BrDHFR* in fourth true leaves of B9 and B11 after mock or 50 μM folinic acid treatment. Expression was normalized to *BrPP2A* and expressed relative to the corresponding mock control. Data are means ± SE (n = 6 plants per genotype per treatment; one leaf per plant). (b, c) Targeted LC-MS/MS quantification of folate intermediates in fourth true leaves of B9 (b) and B11 (c) after mock or 50 μM folinic acid treatment. Data are means ± SD of 5 plants per genotype per treatment. Asterisks represent significant differences from the corresponding mock control (two-tailed Student’s *t*-test: \*\**P* < 0.01, \*\*\**P* < 0.001).

To resolve how external folate inputs yielded contrasting phenotypic outcomes between parental lines, we profiled folate intermediate dynamics by LC-MS/MS. In B9, folinic acid application led to a marked accumulation of 5-formyl-THF and a reduction in endogenous 5-methyl-THF and THF pools **(Fig. 4b)**. This metabolic shift reflects altered folate homeostasis despite reduced *BrDHFR* expression. The increase in *Bra.A03CYCB1;2* expression may reflect a cellular response associated with altered folate availability and cell cycle progression. Conversely, B11 exhibited only a modest increase in 5-formyl-THF accumulation, while endogenous 5-methyl-THF and THF pools remained unchanged **(Fig. 4c)**. This minimal change in the folate pool of B11 was accompanied by no increase in *Bra.A03CYCB1;2*, aligning with its limited growth response to folinic acid.

### Inhibition of DHFR-dependent folate metabolism strongly suppresses accelerated vegetative growth in B9 ⅹ B11

To evaluate the developmental dynamics underlying growth heterosis, we established a size-matched comparison. The fourth true leaf area of B9 ⅹ B11 at 16 DAS reached an area statistically comparable to that of 21-day-old B9 and B11, prior to further expansion of the hybrid leaf by 21 DAS **(Fig. 5a)**. Because the fourth true leaf of the parental lines was not yet available at 16 DAS, we compared *BrDHFR* and *Bra.A03CYCB1;2* transcript levels in the hybrid at 16 and 21 DAS with those in the parents at 21 DAS **(Fig. 5b)**. Among the 21-DAS leaves, B9 exhibited the highest expression for both genes, whereas B9 ⅹ B11 resembled B11 in *BrDHFR* expression and showed the lowest *Bra.A03CYCB1;2* transcript level across all groups. In contrast, the younger hybrid leaves at 16 DAS displayed a distinct pattern: *Bra.A03CYCB1;2* expression was significantly higher than that at 21 DAS and comparable to B11, while *BrDHFR* followed a similar upward trend without reaching significance. Together, these results indicate that the hybrid leaf reached the parental size earlier, accompanied by higher *Bra.A03CYCB1;2* expression during this phase than at 21 DAS, yet remaining within parental levels.

**Fig 5.**
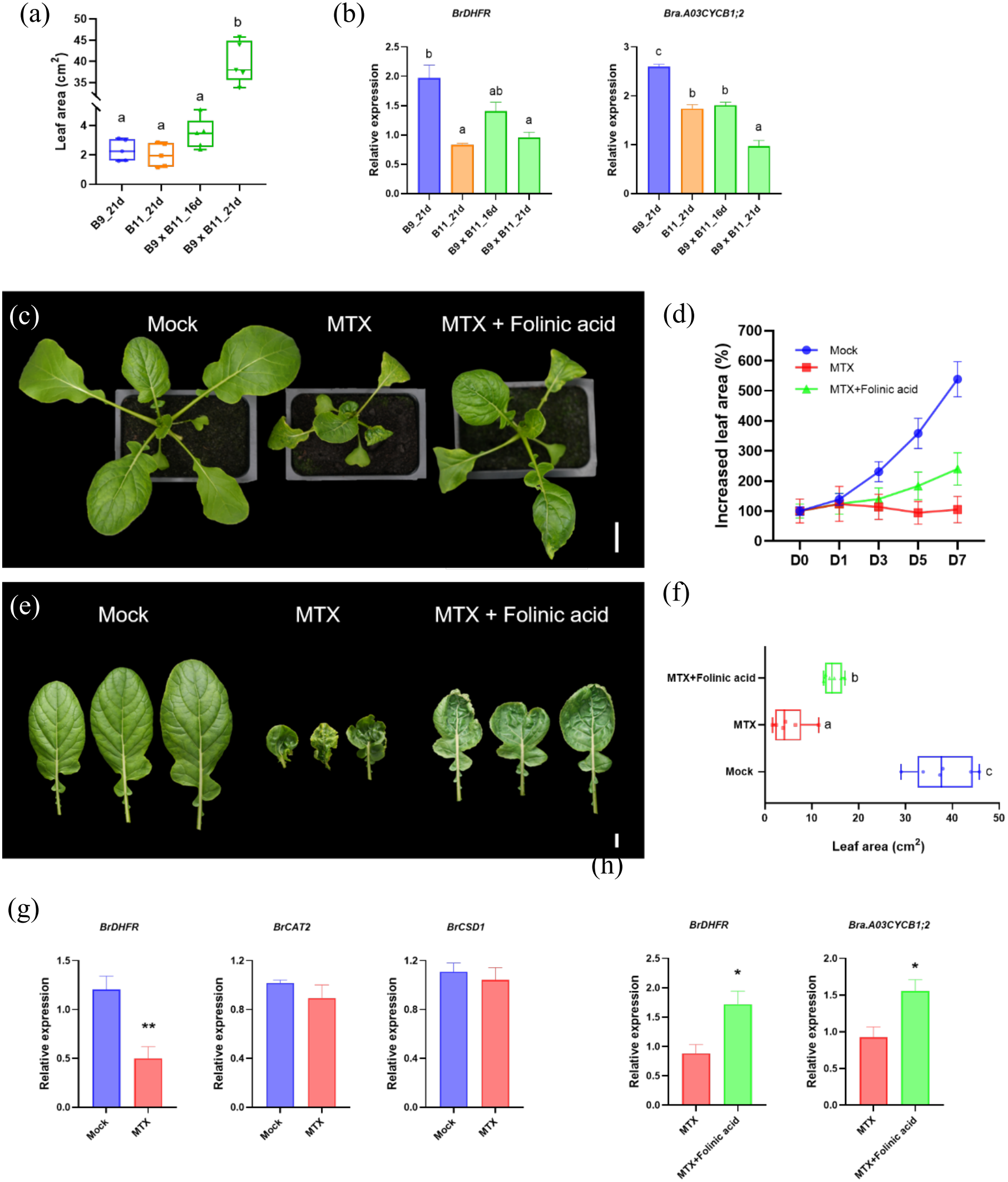
MTX suppresses accelerated leaf expansion in B9 ⅹ B11, and folinic acid partially rescues growth. (a) Fourth true leaf area of B9 ⅹ B11 at 16 DAS and B9, B11, and B9 ⅹ B11 at 21 DAS (n = 6 plants per group; one leaf per plant). (b) Relative expression of *BrDHFR* and *Bra.A03CYCB1;2* in fourth true leaves of B9 and B11 at 21 DAS and the B9 ⅹ B11 at 16 and 21 DAS. Expression was normalized to *BrPP2A* and expressed relative to B9 ⅹ B11_21d. Data are means ± SE (n = 5 plants per group; one leaf per plant). (c) Representative phenotypes of B9 ⅹ B11 at 21 DAS following mock or MTX or MTX + folinic acid treatment. MTX (10 μM) was applied once at Day 0 (14 DAS); folinic acid (50 μM) was applied daily for 7 days in the co-treatment group. Scale bar, 3 cm. (d) Relative leaf-area trajectory from Day 0 to Day 7. Data are means ± SD (n = 6 plants per treatment). (e) Representative fourth true leaves at 21 DAS. Scale bar = 1 cm. (f) Fourth true leaf area at 21 DAS. (n = 6 plants per treatment; one leaf per plant). (g) Relative expression levels of *BrDHFR*, *BrCAT2*, and *BrCSD1* in fourth true leaves following mock or MTX treatments. Expression was normalized to *BrPP2A* and expressed relative to the corresponding mock control. Data are means ± SE (n = 5 plants per treatment; one leaf per plant). (h) Relative expression levels of *BrDHFR* and *Bra.A03CYCB1;2* in fourth true leaves following MTX or MTX + folinic acid treatment. Expression was normalized to *BrPP2A* and expressed relative to the MTX-treated plants. Data are means ± SE (n = 5 plants per treatment; one leaf per plant). Different letters in (a), (b), and (f) indicate significant differences within each comparison (one-way ANOVA followed by Tukey’s HSD test, *P* < 0.05). Asterisks represent significant differences from mock in (g) or MTX in (h) (two-tailed Student’s *t* test: \**P* < 0.05, \*\**P* < 0.01).

To test whether DHFR-dependent folate metabolism is required for maintaining accelerated leaf expansion in B9 ⅹ B11, we treated plants with the DHFR inhibitor methotrexate (MTX; 10 μM) (Li et al., 2023; De Lepeleire *et al*., 2025). A single foliar application of MTX at Day 0 strongly suppressed the accelerated leaf expansion of B9 ⅹ B11, resulting in a cessation of leaf area accumulation from Day 1 to Day 7 compared with the substantial expansion observed in mock-treated plants **(Figs 5c, 5d)**. MTX treatment also constrained leaf morphogenesis, reducing the fourth true leaf area from ∼40 cm^2^ in mock-treated plants to ∼5 cm^2^ in MTX-treated plants **(Figs 5e, 5f)**. To confirm the transcriptional response to MTX treatment, we measured the expression of *BrDHFR* and ROS-scavenging marker genes in fourth true leaves at Day 7 **(Fig. 5g)**. MTX significantly decreased *BrDHFR* transcript levels, suggesting that DHFR-dependent folate metabolism was perturbed. Moreover, transcript levels of ROS-scavenging markers, *catalase 2* (*BrCAT2*) and *Cu/Zn superoxide dismutase 1* (*BrCSD1*) (Krishnamurthy and Rathinasabapathi, 2013; Mishra et al., 2023; Jomova et al., 2024), remained unchanged between mock- and MTX-treated B9 ⅹ B11 plants. The stability of these markers suggests the absence of a generalized oxidative-stress response. Together with the growth phenotype, these results support a specific effect of MTX on DHFR-dependent folate metabolism and cell cycle progression.

To test whether folinic acid can alleviate MTX-induced growth suppression, we performed a chemical rescue by co-applying folinic acid with MTX. Folinic acid partially rescued the growth trajectory of the B9 ⅹ B11, alleviating MTX-induced growth inhibition **(Figs 5c, 5d)**. Quantitative analysis of the fourth true leaf confirmed a significant recovery in leaf area upon folinic acid co-treatment compared with MTX-treated plants **(Figs 5e, 5f)**. At the molecular level, this phenotypic rescue was associated with significant transcriptional upregulation of both *BrDHFR* and *Bra.A03CYCB1;2* expression **(Fig. 5h)**, indicating partial recovery of folate-associated metabolic capacity and G2/M phase cell cycle marker expression. Collectively, these findings support a requirement for DHFR-dependent folate metabolism in maintaining the MTX-sensitive accelerated leaf expansion of B9 ⅹ B11.

## Discussion

A key challenge in plant heterosis research lies in bridging the gap between descriptive multi-omics characteristics and the metabolic dynamics associated with, and potentially contributing to, tissue expansion (Wu et al., 2021b; Li et al., 2022; Lei et al., 2025). Although global metabolomics has revealed extensive temporal metabolic remodeling in hybrid progeny, assessing an individual metabolite in isolation often fails to establish metabolic causality. Traditional metabolomics frameworks treat biochemical intermediates as isolated variables, which can lead to severe multicollinearity in highly connected networks and mask physiologically relevant metabolic associations (Andorf et al., 2009; Rosato et al., 2018). By implementing a multivariable functional segregation framework, our study addressed this statistical problem, supporting the interpretation that the 1C-folate network acts as an integrated metabolic module associated with leaf expansion. Through the conceptual aggregation of THF and 5-formyl-THF into a 1C-folate DNA synthesis pool topologically segregated from the 5-methyl-THF, our quantitative modeling identified transgressive allocation of THF/5-formyl-THF-associated folate pool as a metabolic feature strongly associated with leaf expansion **(Fig. 2**; **Table 1)**. This framework moves beyond single-metabolite correlations to identify a functional folate module associated with leaf expansion and highlights the potential relevance of folate pool configuration for leaf growth capacity.

In addition to primary metabolic supply, the rapid leaf expansion during hybrid vigor requires precise developmental coordination between phytohormone triggers and cellular biosynthetic capacity (Fujimoto *et al*., 2012; Groszmann *et al*., 2015; Wang et al., 2019). Our structural equation modeling and path analysis do not support a simple linear cascade wherein *t*ZR acts solely through the folate pathway **(Fig. S5)**. Instead, both *t*ZR and the 1C-folate DNA synthesis pool have parallel direct associations with leaf expansion. This pattern is consistent with parallel contributions of *t*ZR signaling and the 1C-folate DNA synthesis pool to leaf expansion, in which vegetative growth is likely to depend on the coordination of developmental cues and metabolic supply. In higher plants, cytokinins are well-established regulators of cell division, stimulating meristematic activity by activating cyclin-dependent kinases and cell cycle machinery (Werner et al., 2001). However, hormonal signaling alone may be insufficient to support accelerated growth when folate-dependent metabolic capacity is limited. Our findings align with the concept that heterotic growth is not governed by a single linear pathway. Instead, hybrid performance may arise from the convergence of parallel regulatory modules that help coordinate metabolic supply with the demands of cell proliferation.

An informative observation from the complementation assays is the genotype-specific response to folinic acid: B9 showed a significant increase in leaf expansion, whereas B11 did not. This divergence suggests that natural variation in folate metabolism may influence cellular responsiveness to exogenous folate. Notably, the growth response in B9 was accompanied by lower THF and 5-methyl-THF concentrations despite substantial 5-formyl-THF accumulation **(Fig. 4b)**. This pattern highlights a reconfiguration of folate pools rather than a uniform increase in folate abundance. We propose that daily folinic acid supplementation supports growth-associated 1C metabolism by replenishing folate inputs and promoting the utilization and redistribution of folate intermediates. Under this model, smaller THF and 5-methyl-THF pools may reflect greater utilization relative to replenishment, linking altered folate allocation to the increased epidermal cell number and *Bra.A03CYCB1;2* expression observed in B9 **(Figs 3e, 4a)**. On the other hand, the limited response of B11 may reflect a stable folate pool configuration. The modest increase in 5-formyl-THF and the minimal change in endogenous 5-methyl-THF and THF pools after folinic acid treatment point to regulatory constraints on folate metabolism in B11 **(Fig. 4c)**. This metabolic stability may help explain the limited growth response of B11 to folinic acid **(Figs 3a, 3b)**. Given that heterosis often arises from the complementarity of contrasting metabolic set points, this divergence highlights the evolutionary potential of hybridization between genetically distinct parents (Labroo et al., 2021). By combining the metabolic characteristics of divergent parents, B9 ⅹ B11 may establish a folate profile associated with enhanced leaf expansion and biomass accumulation.

At the tissue level, our findings connect primary metabolism and macro-morphological traits by demonstrating that folate metabolism is associated with cellular kinetics. Leaf size is determined by the coordination between cell proliferation (hyperplasia) and cell expansion (hypertrophy) (Horiguchi et al., 2006). While cell division and cell expansion are often ascribed to hormonal signaling (Ali et al., 2020), our results suggest that folate-associated metabolic resource availability influences these morphogenetic processes **(Figs 3c-3f)**. 1C metabolism may modulate the active mitotic window in young leaves, in association with changes in the 1C-folate DNA synthesis pool and G2/M phase cyclin expression **(Figs 4a, 4b)**. Greater epidermal cell number may provide a larger basis for subsequent growth, although the contribution to tissue-level biomass heterosis remains to be tested.

Beyond the chemical complementation of the 1C-folate pool, size-matched analysis highlights the developmental progression of heterotic leaf expansion. The fourth true leaf of B9 ⅹ B11 had already reached the area of 21-day-old parental leaves by 16 DAS and subsequently expanded to a much larger size at 21 DAS **(Fig. 5a)**. These results identify accelerated early leaf development as a component of heterotic leaf expansion in B9 ⅹ B11, with transcript analysis further revealing stage-dependent gene expression within the hybrid. In the hybrid, *Bra.A03CYCB1;2* expression was significantly higher at 16 DAS than at 21 DAS, while *BrDHFR* showed the same directional trend **(Fig. 5b)**. Because the hybrid reached parental-level expression much earlier within a leaf destined to surpass the parental size, its growth advantage likely relies on developmental progression rather than elevated transcript abundance per se. The same window coincides with the period in which DHFR inhibition collapsed leaf expansion, linking the early developmental window to folate-dependent metabolism. In contrast, B9 showed the highest expression of both genes despite limited expansion, which indicates that transcript abundance alone does not determine leaf size and may reflect a compensatory response in this parent. Consistent with this, chemical perturbation established that this early expansion phase depends on DHFR-dependent folate metabolism. Folinic acid enters the 1C pool downstream of DHFR via 5,10-methenyl-THF, and its ability to partially restore leaf expansion and raise *BrDHFR* and *Bra.A03CYCB1;2* transcript levels relative to MTX alone **(Figs 5c-5f**, **5h)** therefore provides functional evidence that folate-dependent processes contribute to the MTX-sensitive growth response. The incomplete rescue may reflect limited foliar delivery, inadequate metabolic compensation, or additional MTX effects. The contrasting *BrDHFR* responses to folinic acid in parental lines and MTX-treated hybrids further highlight context-dependent transcriptional regulation **(Figs 4a, 5h)**.

Although folate flux and DHFR activity were not directly measured, and genetic validation and additional hybrid combinations are needed to establish mechanism and generality, the convergence of metabolic, developmental, and chemical-rescue evidence supports a functional role for folate metabolism in sustaining accelerated early leaf expansion in B9 ⅹ B11.

## Acknowledgements

We thank the Fungal Patho-Biology Group for discussions and suggestions. We are grateful to Paula Tan from Eunyoung Chae Lab (University of Oxford, United Kingdom) for germplasm maintenance. Our sincere thanks to the NUS Environmental Research Institute (NUS, Singapore) for help with metabolomics analysis. Grant funding support from the Singapore Food Agency (SFS_RND_SUFP_002_04) to E.C and N.I.N is duly acknowledged. We thank Temasek Life Sciences Laboratory (Singapore) for intramural research funding to N.I.N. C-Y.C acknowledges funding from the National Research Foundation, Singapore under the NRF Postdoctoral Associate program.

## Author contributions

C-Y.C., and N.I.N designed the experiments. C-Y.C and D.H. propagated the accessions and derived lines for seed production. C-Y.C., performed all the experiments. C.-Y.C., and N.I.N. interpreted and analyzed the data, compiled the results, and co-wrote the manuscript. N.I.N and E.C. provided funding support, supervision and resources, and overall project management. All authors approved the final version of the manuscript.

## Data availability

The *Brassica rapa* lines generated in this study will be made available on request for non-commercial use. The MS/metabolomics data reported here are available from MetaboLights database under accession number MTBLS16465. All data reported in this paper will be shared by the lead contact upon request. This paper does not report original code. Additional information required to reanalyze the data reported in this study (MetaboLights database, accession MTBLS16465) is available from the lead contact upon request.

## Supplementary Figures

**Fig. S1** Untargeted metabolomic profiles of *Brassica rapa* leaves at 14 DAS.

**Fig. S2** Untargeted metabolomic profiles of *Brassica rapa* leaves at 21 DAS.

**Fig. S3** Exploratory associations between early metabolic pathway activity scores and subsequent leaf area.

**Fig. S4** Endogenous phytohormone concentrations and their associations with leaf growth.

**Fig. S5** Exploratory path analysis of *t*ZR, the operational folate pool, and leaf expansion.

**Fig. S6** Foliar THF treatment does not significantly alter B9 leaf growth.

**Fig. S7** Epidermal cell morphology following folinic acid treatment.

## Supplementary Tables

**Table S1**. Optimized LC-MS parameters for metabolic profiling.

**Table S2**. Primers used in qRT-PCR.

**Table S3.** Summary of the top 5 enriched metabolic pathways at 14 and 21 DAS.

## Supplementary Dataset

**Dataset S1.** Untargeted Metabolomics of B9, B11 and *F*1 hybrid B9 ⅹ B11.

**Dataset S2.** Nicotinates and folates identified in B9, B11, and *F*1 hybrid B9 ⅹ B11.

## References

1. Ali, S., Khan, N., and Xie, L. (2020). Molecular and Hormonal Regulation of Leaf Morphogenesis in Arabidopsis. Int J Mol Sci 21. 10.3390/ijms21145132.

2. Andorf, S., Gärtner, T., Steinfath, M., Witucka-Wall, H., Altmann, T., and Repsilber, D. (2009). Towards systems biology of heterosis: a hypothesis about molecular network structure applied for the Arabidopsis metabolome. EURASIP J Bioinform Syst Biol 2009, 147157. 10.1155/2009/147157.

3. Araújo, T.A.d.N.d., Vendruscolo, E.P., Binotti, F.F.d.S., Costa, E., Lima, S.F.d., Sant’Ana, G.R., and Bortolheiro, F.P.d.A.P. (2024). Nicotinamide Increases the Physiological Performance and Initial Growth of Maize Plant. International Journal of Agronomy 2024, 5567314. 10.1155/2024/5567314.

4. Chen, C.Y., and Naqvi, N.I. (2025). Endophytic mycobiont provides growth benefits via a phenylpropanoid-auxin axis in host plants. Cell Rep 44, 115648.10.1016/j.celrep.2025.115648.

5. De Lepeleire, J., Mishra, R.C., Verstraete, J., Pedroza Garcia, J.A., Stove, C., De Veylder, L., and Van Der Straeten, D. (2025). Folate depletion impact on the cell cycle results in restricted primary root growth in Arabidopsis. Plant Mol Biol 115, 31. 10.1007/s11103-025-01554-0.

6. Ducker, G.S., and Rabinowitz, J.D. (2017). One-Carbon Metabolism in Health and Disease. Cell Metab 25, 27–42. 10.1016/j.cmet.2016.08.009.

7. Fujimoto, R., Taylor, J.M., Shirasawa, S., Peacock, W.J., and Dennis, E.S. (2012). Heterosis of Arabidopsis hybrids between C24 and Col is associated with increased photosynthesis capacity. Proc Natl Acad Sci U S A 109, 7109–7114. 10.1073/pnas.1204464109.

8. Gorelova, V., Ambach, L., Rébeillé, F., Stove, C., and Van Der Straeten, D. (2017). Folates in Plants: Research Advances and Progress in Crop Biofortification. Front Chem 5, 21.10.3389/fchem.2017.00021.

9. Groszmann, M., Gonzalez-Bayon, R., Lyons, R.L., Greaves, I.K., Kazan, K., Peacock, W.J., and Dennis, E.S. (2015). Hormone-regulated defense and stress response networks contribute to heterosis in Arabidopsis F1 hybrids. Proc Natl Acad Sci U S A 112, E6397–6406.10.1073/pnas.1519926112.

10. Gu, K., Chen, C.Y., Selvaraj, P., Pavagadhi, S., Yeap, Y.T., Swarup, S., Zheng, W., and Naqvi, N.I. (2023). Penicillium citrinum Provides Transkingdom Growth Benefits in Choy Sum (Brassica rapa var. parachinensis). J Fungi (Basel) 9. 10.3390/jof9040420.

11. Gutierrez, C. (2009). The Arabidopsis cell division cycle. Arabidopsis Book 7, e0120. 10.1199/tab.0120.

12. Hochholdinger, F., and Baldauf, J.A. (2018). Heterosis in plants. Curr Biol 28, R1089–r1092. 10.1016/j.cub.2018.06.041.

13. Horiguchi, G., Ferjani, A., Fujikura, U., and Tsukaya, H. (2006). Coordination of cell proliferation and cell expansion in the control of leaf size in Arabidopsis thaliana. J Plant Res 119, 37–42. 10.1007/s10265-005-0232-4.

14. Jabrin, S., Ravanel, S., Gambonnet, B., Douce, R., and Rébeillé, F. (2003). One-carbon metabolism in plants. Regulation of tetrahydrofolate synthesis during germination and seedling development. Plant Physiol 131, 1431–1439. 10.1104/pp.016915.

15. Jomova, K., Alomar, S.Y., Alwasel, S.H., Nepovimova, E., Kuca, K., and Valko, M. (2024). Several lines of antioxidant defense against oxidative stress: antioxidant enzymes, nanomaterials with multiple enzyme-mimicking activities, and low-molecular-weight antioxidants. Arch Toxicol 98, 1323–1367. 10.1007/s00204-024-03696-4.

16. Krishnamurthy, A., and Rathinasabapathi, B. (2013). Oxidative stress tolerance in plants: novel interplay between auxin and reactive oxygen species signaling. Plant Signal Behav 8, doi: 10.4161/psb.25761. 10.4161/psb.25761.

17. Labroo, M.R., Studer, A.J., and Rutkoski, J.E. (2021). Heterosis and Hybrid Crop Breeding: A Multidisciplinary Review. Front Genet 12, 643761. 10.3389/fgene.2021.643761.

18. Le, Z., Sevugan, M., Chen, C.Y., Bhattacharya, R., Gupta, A., Li, J., Teo, Z., Shou, Y., Mp, A., Zhong, D., et al. (2025). Microneedle-Based Biofertilizer Delivery Improves Plant Growth Through Microbiome Engineering. Advanced Functional Materials 36.10.1002/adfm.202522554.

19. Lei, Y., Duan, J., Huang, F., Ding, D., Kang, Y., Luo, Y., Chen, Y., Xie, N., and Li, S. (2025). Integrated Transcriptomic and Metabolomic Analysis Reveals Metabolic Heterosis in Hybrid Tea Plants (Camellia sinensis). Genes (Basel) 16. 10.3390/genes16121457.

20. Lerink, L.J.S., de Winter, M.J., Bakker, J.A., Alwayn, I.P.J., Ploeg, R.J., Mulvey, J.F., and Lindeman, J.H.N. (2025). Predicting metabolic preferences through transcriptomics: a data-driven approach to align metabolic signatures with gene expression profiles. Biochem Biophys Rep 44, 102302. 10.1016/j.bbrep.2025.102302.

21. Li, D., Lu, X., Zhu, Y., Pan, J., Zhou, S., Zhang, X., Zhu, G., Shang, Y., Huang, S., and Zhang, C. (2022). The multi-omics basis of potato heterosis. J Integr Plant Biol 64, 671–687. 10.1111/jipb.13211.

22. Li, W., Liang, Q., Mishra, R.C., Sanchez-Mu Oz, R., Wang, H., Chen, X., Van Der Straeten, D., Zhang, C., and Xiao, Y. (2021). The 5-formyl-tetrahydrofolate proteome links folates with C/N metabolism and reveals feedback regulation of folate biosynthesis. Plant Cell 33, 3367–3385. 10.1093/plcell/koab198.

23. Li, Y., Luo, J., Chen, R., Zhou, Y., Yu, H., Chu, Z., Lu, Y., Gu, X., Wu, S., Wang, P., et al. (2023). Folate shapes plant root architecture by affecting auxin distribution. Plant J 113, 969–985. 10.1111/tpj.16093.

24. Lou, P., Woody, S., Greenham, K., VanBuren, R., Colle, M., Edger, P.P., Sartor, R., Zheng, Y., Levendoski, N., Lim, J., et al. (2020). Genetic and genomic resources to study natural variation in Brassica rapa. Plant Direct 4, e00285. 10.1002/pld3.285.

25. Mishra, N., Jiang, C., Chen, L., Paul, A., Chatterjee, A., and Shen, G. (2023). Achieving abiotic stress tolerance in plants through antioxidative defense mechanisms. Front Plant Sci 14, 1110622. 10.3389/fpls.2023.1110622.

26. Wusigale., and Liang, L. (2020). Folates: Stability and interaction with biological molecules. Journal of Agriculture and Food Research 2, 100039. 10.1016/j.jafr.2020.100039.

27. Nijhout, H.F., Reed, M.C., Budu, P., and Ulrich, C.M. (2004). A mathematical model of the folate cycle: new insights into folate homeostasis. J Biol Chem 279, 55008–55016.10.1074/jbc.M410818200.

28. Niu, Y., Wu, L., Li, Y., Huang, H., Qian, M., Sun, W., Zhu, H., Xu, Y., Fan, Y., Mahmood, U., et al. (2020). Deciphering the transcriptional regulatory networks that control size, color, and oil content in Brassica rapa seeds. Biotechnol Biofuels 13, 90. 10.1186/s13068-020-01728-6.

29. Perrot-Rechenmann, C. (2010). Cellular responses to auxin: division versus expansion. Cold Spring Harb Perspect Biol 2, a001446. 10.1101/cshperspect.a001446.

30. Rébeillé, F., Ravanel, S., Jabrin, S., Douce, R., Storozhenko, S., and Van Der Straeten, D. (2006). Folates in plants: biosynthesis, distribution, and enhancement. Physiologia Plantarum 126, 330–342. 10.1111/j.1399-3054.2006.00587.x.

31. Rosato, A., Tenori, L., Cascante, M., De Atauri Carulla, P.R., Martins Dos Santos, V.A.P., and Saccenti, E. (2018). From correlation to causation: analysis of metabolomics data using systems biology approaches. Metabolomics 14, 37. 10.1007/s11306-018-1335-y.

32. Rusholme, R.L., Higgins, E.E., Walsh, J.A., and Lydiate, D.J. (2007). Genetic control of broad-spectrum resistance to turnip mosaic virus in Brassica rapa (Chinese cabbage). J Gen Virol 88, 3177–3186. 10.1099/vir.0.83194-0.

33. Schwender, J., König, C., Klapperstück, M., Heinzel, N., Munz, E., Hebbelmann, I., Hay, J.O., Denolf, P., De Bodt, S., Redestig, H., et al. (2014). Transcript abundance on its own cannot be used to infer fluxes in central metabolism. Front Plant Sci 5, 668.10.3389/fpls.2014.00668.

34. Shohag, M.J.I., Wei, Y., Zhang, J., Feng, Y., Rychlik, M., He, Z., and Yang, X. (2020). Genetic and physiological regulation of folate in pak choi (Brassica rapa subsp. Chinensis) germplasm. J Exp Bot 71, 4914–4929. 10.1093/jxb/eraa218.

35. Wang, L., Wu, L.M., Greaves, I.K., Dennis, E.S., and Peacock, W.J. (2019). In Arabidopsis hybrids and Hybrid Mimics, up-regulation of cell wall biogenesis is associated with the increased plant size. Plant Direct 3, e00174. 10.1002/pld3.174.

36. Wang, L., Zhang, S., Zhang, Y., Li, J., Zhang, Y., Zhou, D., Li, C., He, L., Li, H., Wang, F., and Gao, J. (2023). Integrative analysis of physiology, biochemistry and transcriptome reveals the mechanism of leaf size formation in Chinese cabbage (Brassica rapa L. ssp. pekinensis). Front Plant Sci 14, 1183398. 10.3389/fpls.2023.1183398.

37. Werner, T., Motyka, V., Strnad, M., and Schmülling, T. (2001). Regulation of plant growth by cytokinin. Proc Natl Acad Sci U S A 98, 10487–10492. 10.1073/pnas.171304098.

38. Wu, W., Du, K., Kang, X., and Wei, H. (2021a). The diverse roles of cytokinins in regulating leaf development. Hortic Res 8, 118. 10.1038/s41438-021-00558-3.

39. Wu, X., Liu, Y., Zhang, Y., and Gu, R. (2021b). Advances in Research on the Mechanism of Heterosis in Plants. Front Plant Sci 12, 745726. 10.3389/fpls.2021.745726.

40. Yang, L., Liu, P., Wang, X., Jia, A., Ren, D., Tang, Y., Tang, Y., Deng, X.W., and He, G. (2021). A central circadian oscillator confers defense heterosis in hybrids without growth vigor costs. Nat Commun 12, 2317. 10.1038/s41467-021-22268-z.

41. Yuan, S., Yong, X., Lu, Y., Lei, Y., Li, W., Shi, Q., and Yao, X. (2024). The Transcription Factor BrNAC19 Acts as a Positive Regulator of the Heat Stress Response in Chinese Cabbage. Horticulturae 10, 1236.

42. Zhu, A., Wang, A., Zhang, Y., Dennis, E.S., Peacock, W.J., and Greaves, A.I.K. (2020). Early Establishment of Photosynthesis and Auxin Biosynthesis Plays a Key Role in Early Biomass Heterosis in Brassica napus (Canola) Hybrids. Plant Cell Physiol 61, 1134–1143.10.1093/pcp/pcaa038.

