## Supplemental Figures and Tables for "One-carbon Folate metabolism drives accelerated leaf expansion in a *Brassica rapa* hybrid"

**Chen et al., BioRxiv / Supporting Information**

The following Supporting Information is available for this article:

### ***Supplementary Figures***

**Fig. S1** Untargeted metabolomic profiles of *Brassica rapa* leaves at 14 DAS.

**Fig. S2** Untargeted metabolomic profiles of *Brassica rapa* leaves at 21 DAS.

**Fig. S3** Exploratory associations between early metabolic pathway activity scores and subsequent leaf area.

**Fig. S4** Endogenous phytohormone concentrations and their associations with leaf growth.

**Fig. S5** Exploratory path analysis of *t*ZR, the operational folate pool, and leaf expansion.

**Fig. S6** Foliar THF treatment does not significantly alter B9 leaf growth.

**Fig. S7** Epidermal cell morphology following folinic acid treatment.

### ***Supplementary Tables***

**Table S1.** Optimized LC-MS parameters for metabolic profiling.

**Table S2.** Primers used in qRT-PCR.

**Table S3.** Summary of the top 5 enriched metabolic pathways at 14 and 21 DAS.

### ***Supplementary Dataset***

**Dataset S1.** Untargeted Metabolomics of B9, B11 and *F*1 hybrid B9 x B11.

**Dataset S2.** Nicotinates and folates identified in B9, B11, and *F*1 hybrid B9 x B11.

### ***Supplementary Figures***

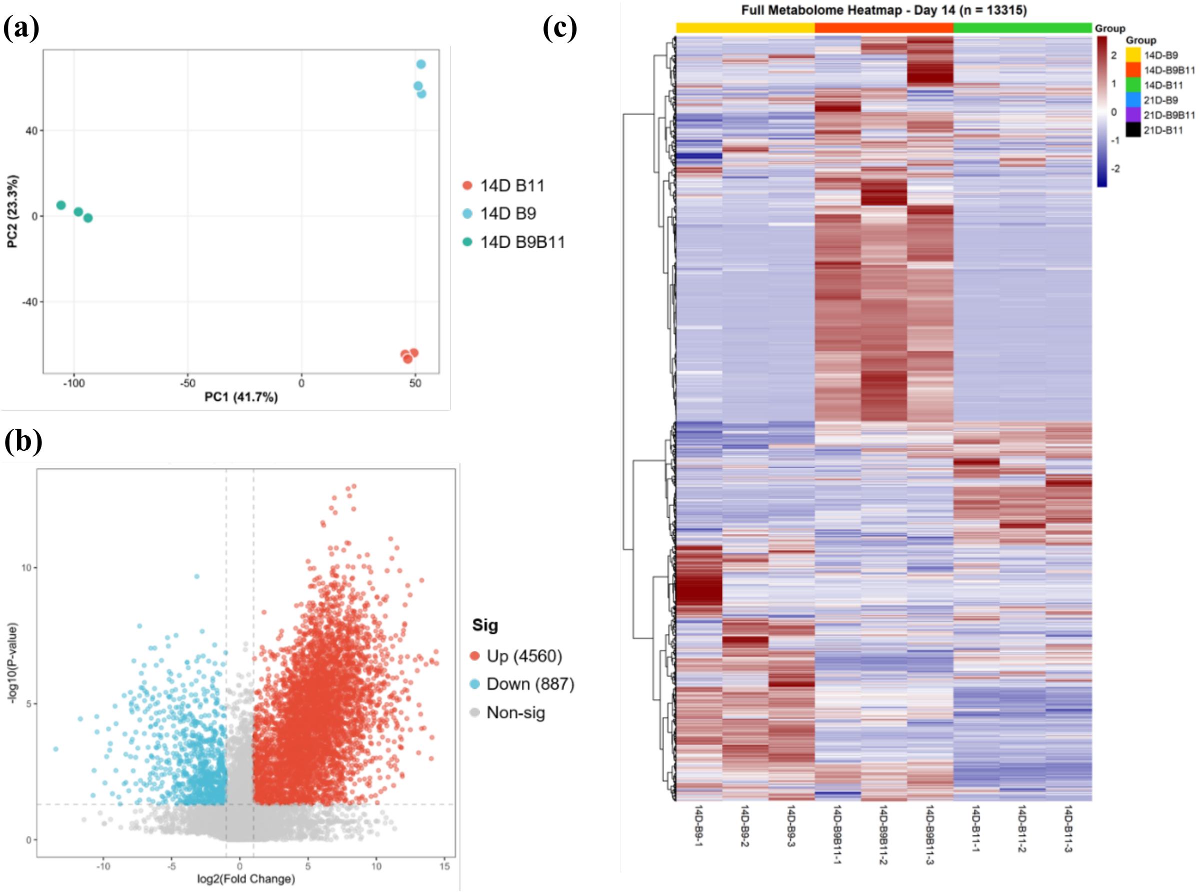



**Fig S1.** Untargeted metabolomic profiles of *Brassica rapa* leaves at 14 DAS.

(a) Principal component analysis of 13,325 detected metabolic features from B9 (cyan), B11 (coral), and B9 x B11 (green). (b) Volcano plot comparing the hybrid with the mid-parent value. The x-axis represents $\log_2$(Fold Change) (Hybrid/Mid-parent average), and the y-axis represents the $-\log_{10}$(*P*-value). Red and blue dots indicate features classified as increased (4560) and decreased (887), respectively. (c) Hierarchical clustering heatmap of relative metabolic feature abundance across samples. Data comprise 3 plants per genotype.

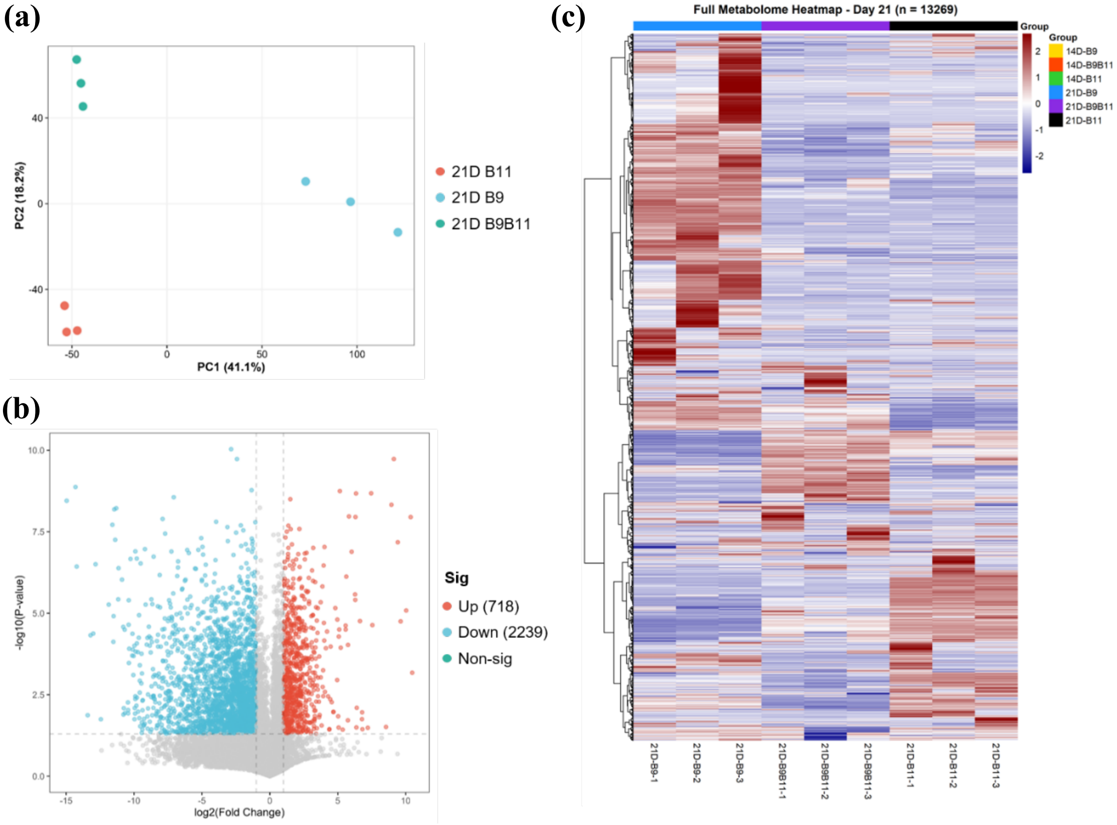



**Fig S2.** Untargeted metabolomic profiles of *Brassica rapa* leaves at 21 DAS.

(a) Principal component analysis of 13,325 detected metabolic features from B9 (cyan), B11 (coral), and B9 x B11 (green). (b) Volcano plot comparing the hybrid with the mid-parent value. The x-axis represents $\log_2$(Fold Change) (Hybrid/Mid-parent average), and the y-axis represents the $-\log_{10}$(*P*-value). Red and blue dots indicate features classified as increased (718) and decreased (2239), respectively. (c) Hierarchical clustering heatmap of relative metabolic feature abundance across samples. Data comprise 3 plants per genotype.

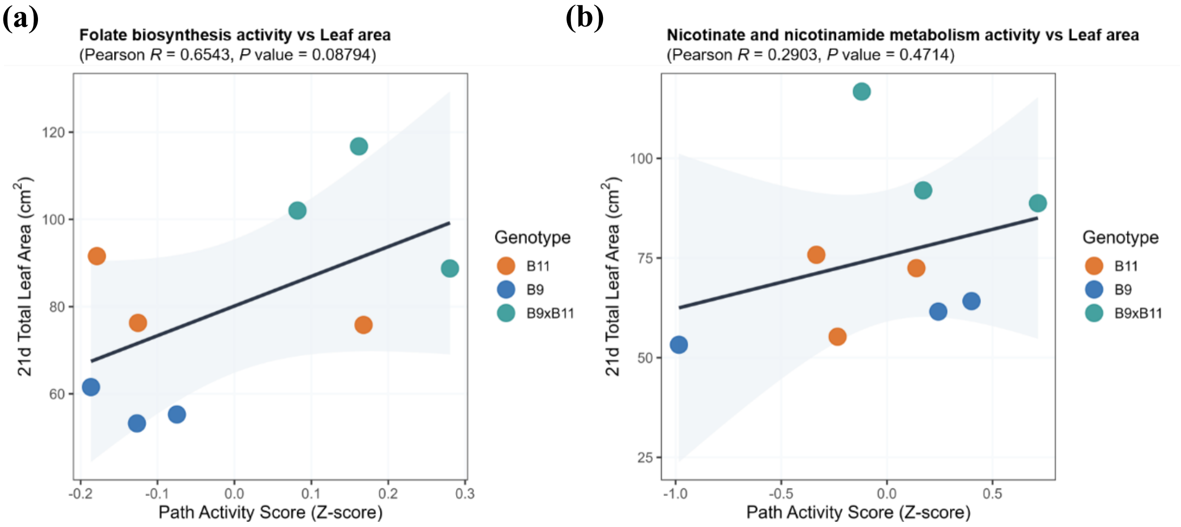


**Fig S3.** Exploratory associations between early metabolic pathway activity scores and subsequent leaf area.

(a, b) Associations of folate biosynthesis (a) and nicotinate and nicotinamide metabolism (b) pathway activity scores at 14 DAS with total leaf area at 21 DAS. Metabolic measurements comprised 3 plants per genotype, and leaf area was measured in 6 plants per genotype. Three leaf-area observations per genotype were subsampled without replacement for alignment with the metabolic measurements over 1,000 iterations. This procedure did not create additional independent biological replicates. Colors indicate B9 (blue), B11 (orange), and B9 x B11 (green). Lines show fitted linear relationships, and shading indicates 95% confidence intervals.

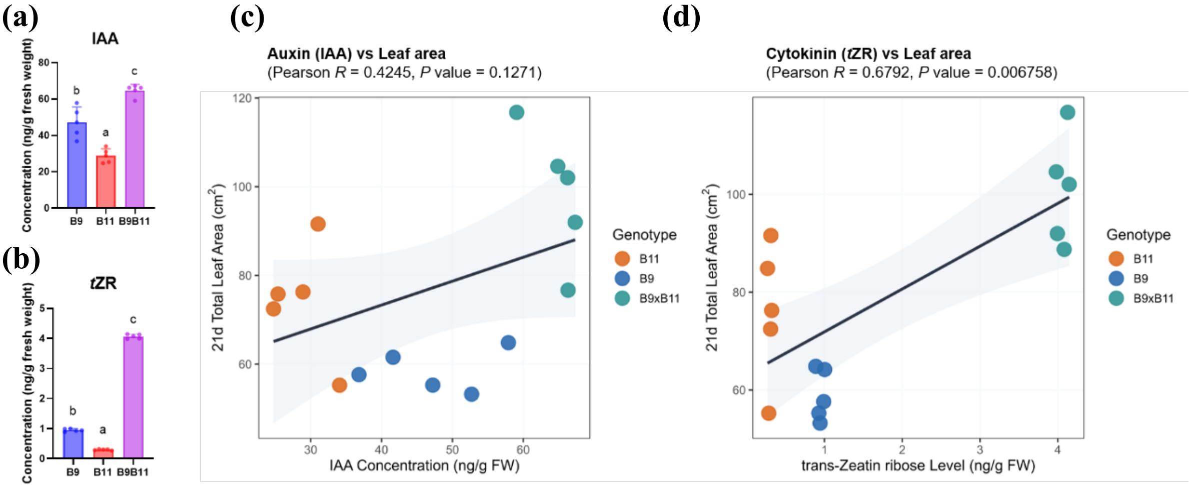


**Fig S4.** Endogenous phytohormone concentrations and their associations with leaf growth.

(a, b) Targeted LC-MS/MS quantification of IAA (a) and *t*ZR (b) in B9, B11, and B9 x B11 at 14 DAS. Concentrations are expressed as ng/g fresh weight. Data are presented as means ± SD of 5 plants per genotype. Different letters indicate statistically significant differences among genotypes within each hormone (one-way ANOVA followed by Tukey's post-hoc test, $P < 0.05$). (c, d) Associations of IAA (c) and *t*ZR (d) concentrations at 14 DAS with total leaf area at 21 DAS. Leaf area was measured in 6 plants per genotype, and 5 observations per genotype were subsampled without replacement for alignment with hormone measurements over 1,000 iterations. This procedure did not create additional independent biological replicates. Colors indicate B9 (blue), B11 (orange), and B9 x B11 (green). Lines show fitted linear relationships, and shading indicates 95% confidence intervals.

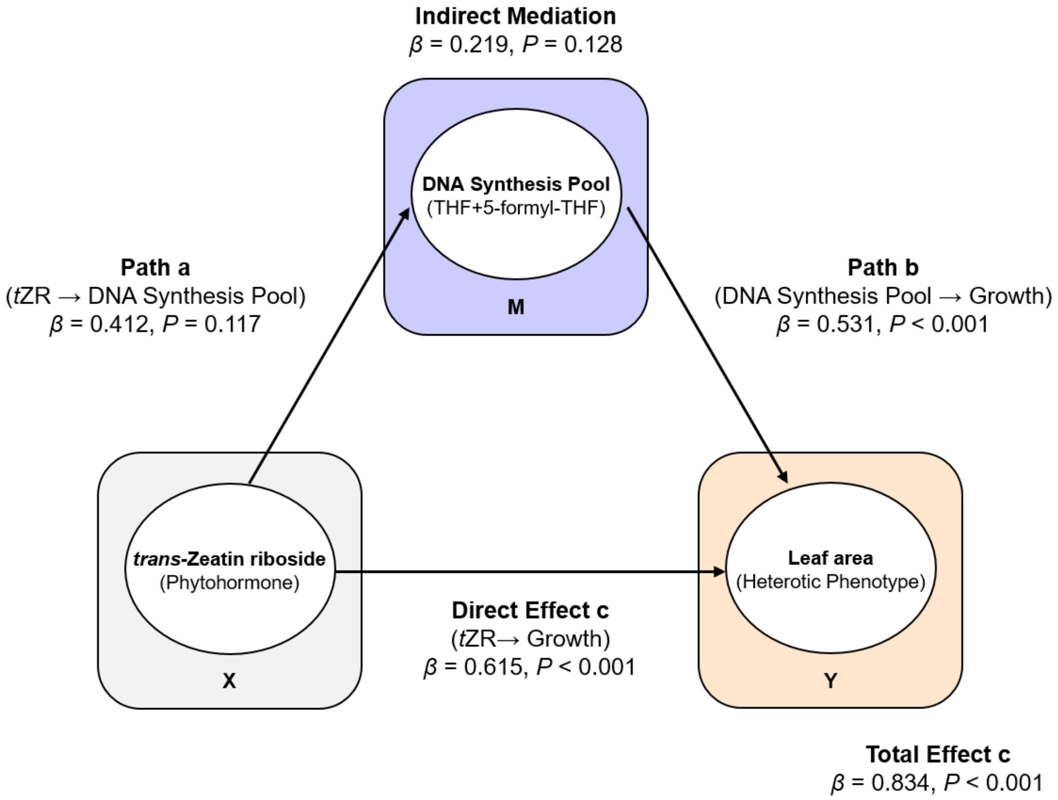


**Fig S5.** Exploratory path analysis of *t*ZR, the operational folate pool, and leaf expansion.

The path diagram illustrates hypothesized associations among *t*ZR concentration, the operational THF/5-formyl-THF-associated 1C-folate DNA synthesis pool at 14 DAS, and total leaf area at 21 DAS. Arrows indicate the direction specified in the model and do not establish causal relationships. Standardized path coefficients, bootstrap standard errors, and bootstrap *P*-values are shown. The model used 1,000 bootstrap resamples as described in Methods. Bootstrap resampling did not generate additional independent biological replicates.

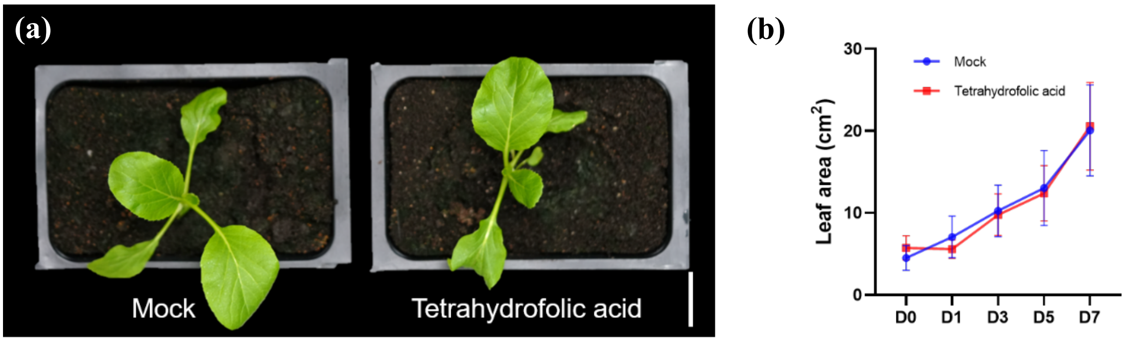


**Fig S6.** Foliar THF treatment does not significantly alter B9 leaf growth.

(a) Representative B9 at 21 DAS after daily foliar application of mock control or 50 μM THF. Scale bar, 3 cm. (b) Total leaf-area trajectories during treatment from Day 0 to Day 7. Data represent the means ± SD (12 plants per treatment). No significant differences were detected between treatments at the measured time points (two-tailed Student’s *t* test, $P > 0.05$).

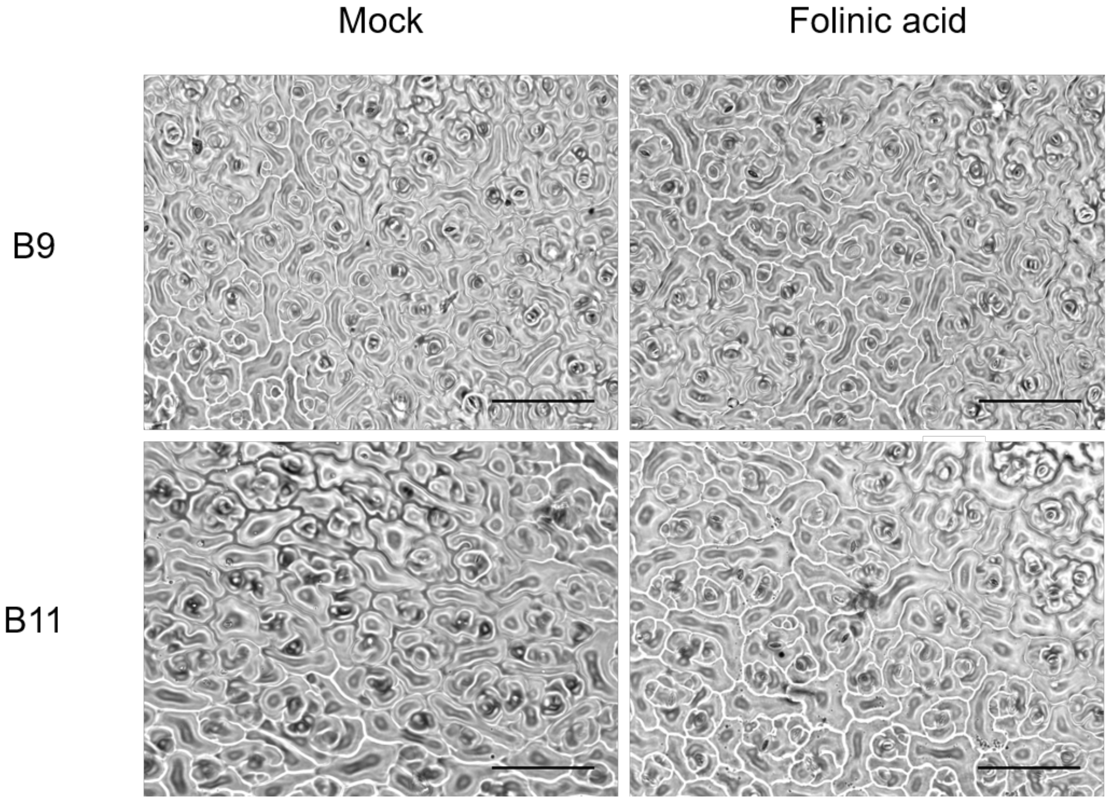


**Fig S7.** Epidermal cell morphology following folinic acid treatment.

Representative epidermal imprints from fourth true leaves of B9 and B11 following mock or 50 μM folinic acid treatment. Images are from one representative plant per genotype per treatment and correspond to cell number and cell area in Figs 3e and 3f. Scale bars, 100 μm.

### ***Supplementary Tables***

**Table S1.** Optimized LC-MS parameters for metabolic profiling

| Molecular name | Retention time (min) | Scan mode (ESI) | MRM precursor ion | MRM product ion |
| --- | --- | --- | --- | --- |
| Indol-3-acetic acid (IAA) | 4.533 | - | 173.8 | 129.8 |
| *trans*-Zeatin riboside (*t*ZR) | 3.062 | + | 352.2 | 136.0 |
| Tetrahydrofolate (THF) | 1.314 | + | 446.2 | 229.1 |
| 5-methyl-tetrahydrofolate (5-methyl-THF) | 1.983 | + | 460.2 | 313.1 |
| 5-formyl-tetrahydrofolate (5-formyl-THF) | 1.316 | + | 474.2 | 327.1 |

**Table S2.** Primers used in qRT-PCR

| Gene name | Forward primer (5'-3') | Reverse primer (5'-3') |
| --- | --- | --- |
| *Bra.A02CYCB1;2* | TGCGAAGATCCAGAACAAAAAC | TAAGGGAACAGAGACGAGGTTT |
| *Bra.A03CYCB1;2* | CGTTGATGATATGTACGCGTTT | TTCTCATTCACATCGGTCTGAA |
| *Bra.A07CYCB2;4* | CATTACAAGTTCGAGCTGATGG | GCTAGCAACATAGCAGTTACAC |
| *BrDHFR* | TTCCTCCCAAGTCCTCCTCA | TTTCCCGTCTTTACCGATGC |
| *BrPP2A* | ACCGTGGCTACTATTCAG | GCAGTAAGAGGAAGATAATCG |
| *BrCAT2* | TCCACTCATTGTCCGTTTCTC | CCATGACTCTCCAGTTCTCTTG |
| *BrCSD1* | GACTGGAACTGTTTCTGGTCTTA | TCTGGCTGTCAGTGATTGTG |

**Table S3.** Summary of the top 5 enriched metabolic pathways at 14 and 21 DAS.

| Day | Pathway | $P$-value | $\log_2$FC | Hits |
| --- | --- | --- | --- | --- |
| 14 | Folate biosynthesis | 0.02115 | 1.55438 | 9 |
| | Nicotinate and nicotinamide metabolism | 0.02118 | 0.65836 | 4 |
| | Tryptophan metabolism | 0.07889 | 0.75289 | 3 |
| | Zeatin biosynthesis | 0.14673 | 3.7415 | 3 |
| | Fatty acid degradation | 0.17290 | 2.54384 | 5 |
| 21 | Porphyrin metabolism | 0.010291 | -1.04789 | 14 |
| | Tyrosine metabolism | 0.017839 | 0.37722 | 3 |
| | Pantothenate and CoA biosynthesis | 0.017389 | -0.45802 | 5 |
| | Isoquinoline alkaloid biosynthesis | 0.040373 | 0.87541 | 2 |
| | Tryptophan metabolism | 0.067856 | 0.07103 | 3 |
